# Excitable calcium-mechanical dynamics drive embryonic epithelial morphogenesis

**DOI:** 10.64898/2026.12.23.773777

**Authors:** Lorenzo Mattolini, Jorge Barrasa-Fano, Muskaan Verma, Sergei Grebenyuk, Sofya Lukashevich, Xinyu Jia, Elena Ramis-Bravo, Suresh Poovathingal, Kristofer Davie, Francesca Sgualdino, Julie Van Lent, Marta Wojno, Jeroen Lammertyn, Nicola Elvassore, Abdel Rahman Abdel Fattah, Charlene Guillot, Benjamin Gorissen, Stein Aerts, Eirini Maniou, Adrian Ranga

## Abstract

Embryonic tissues are sculpted by collective cell deformations yet how these deformations are initiated and coordinated remains poorly understood. Epithelia are generally considered non-excitable, and their shape changes are thought to unfold slowly and continuously rather than through fast, propagating signals. Here, we show that epithelial folding can instead be driven by excitable dynamics, in which spontaneous multicellular calcium waves trigger bursts of tissue deformation. We reveal using high-speed imaging of human neural tube organoids that calcium waves arise specifically during folding morphogenesis and precede midline-directed tissue displacements. We find that IP₃R-dependent calcium release and gap junction-mediated wave propagation trigger zones of actomyosin-driven deformation, while mechanosensitive channels tune wave frequency. Optochemical calcium release is sufficient to induce deformation in healthy organoids but fails in spina bifida patient-derived organoids. Analogous calcium waves precede local tissue movements in chick embryos. Excitable calcium-mechanical coupling thus emerges as an organizing principle of embryonic morphogenesis.

## INTRODUCTION

How embryos generate reproducible tissue shapes from the collective behaviour of many cells remains a central question in developmental biology. Morphogenesis is classically viewed as the product of gradual and continuous changes in cell shape, position and mechanics, orchestrated by morphogen gradients and genetic programmes^1,2^. Yet live imaging at increasing temporal resolution has revealed that many epithelial shape changes are punctuated rather than smooth: apical constriction, junction remodelling, convergent extension and dorsal closure all proceed through pulsed actomyosin contractions that are stabilized by ratchet-like mechanisms^3–6^. Tissue-scale morphogenesis may therefore emerge from the integration of many discrete, local events, raising the question of how such events are initiated, propagated and coordinated across cells.

A powerful framework for understanding how local events become coordinated at larger scales is that of excitable systems. Excitable media rest in a stable state, respond to suprathreshold perturbations with a stereotyped and transient activity, propagate this response to coupled neighbours, and return to rest through a refractory period^7,8^. Although excitability is classically associated with neurons and cardiomyocytes, it is increasingly recognized as a recurring principle of embryonic development^9,10^, from the calcium waves that accompany fertilization^11^ and the mitotic trigger waves that synchronize early cleavage divisions^12^, to the excitable Rho-actin cortex^13^, propagating ERK waves that orient collective migration and pace regeneration^14–16^, the segmentation clock^17^ and human axial elongation^18^. Whether excitable dynamics directly drive the mechanical deformations that shape embryonic epithelia, however, has remained unclear.

Calcium is a prime candidate to link excitable signalling to tissue mechanics. Intercellular calcium waves arise as emergent properties of IP_3_-dependent calcium mobilization across sheets of gap junction-coupled cells^19^ and have been proposed as mediators of excitable tissue behaviour^20^, while calcium directly regulates actomyosin contractility^21,22^. Calcium transients and waves accompany many developmental and epithelial processes^23^, including *Drosophila* imaginal disc development and injury responses^20,24^, tissue patterning of the *Drosophila* eye, where gap junction-propagated waves coordinate actomyosin contraction^25^, anterior patterning of the mouse embryo^26^, cell extrusion^27^ and the coordinated waves of apical constriction that follow epithelial wounding^28^. However, because calcium dynamics unfold over seconds whereas morphogenesis is typically imaged at minute-scale intervals^29–31^, it has remained difficult to establish whether multicellular calcium waves instruct tissue deformation, or merely accompany it.

The formation of the neural tube represents a paradigmatic example of epithelial morphogenesis, in which an initially flat neuroepithelium bends, folds and converges to form a closed epithelial tube^32,33^. Failure of this process causes severe neural tube defects, including spina bifida and anencephaly, among the most common congenital malformations in humans^34^. Calcium signalling has long been implicated in neurulation^21,35–42^: calcium antagonists disrupt neural tube closure in chick embryos^43^, calcium transients and waves appear during *Xenopus* neural tube development^44–46^, and mutations in calcium signalling components result in open anterior neural folds in mouse embryos^47^. These studies established that calcium is required for neurulation, but whether neural tube morphogenesis itself operates as an excitable system, in which multicellular calcium waves instruct discrete tissue deformations, has remained unknown.

Addressing this question requires simultaneous, high-speed access to signalling and tissue mechanics during an ongoing morphogenetic process, together with acute local perturbation. Stem cell-derived organoids provide such experimental access to stages of early human development that otherwise cannot be investigated, and have revealed how geometry^48–50^, symmetry breaking^18,51–53^, cell fate specification^50,54,55^ and epithelial mechanics^48,56–61^ generate complex neural tissue architecture^62–65^. Human neural tube organoids in particular recapitulate tissue folding and neural tube-like closure^48^, yet whether dynamic multicellular signalling events coordinate these morphogenetic transitions, and at what spatiotemporal scale they occur, has remained unexplored.

Here we combine photopatterned human neural tube organoids with high-temporal-resolution dual-channel imaging, spatial transcriptomics, acute pharmacological and optochemical perturbations, patient-derived disease models, computational modelling and live imaging of chick embryos to show that neural tube folding operates as an excitable calcium-mechanical system. Spontaneous multicellular calcium waves emerge specifically during folding, precede and trigger discrete local morphogenetic events through IP_3_R-dependent calcium release, gap junction-mediated propagation and actomyosin contractility, and are sufficient to induce tissue deformation when activated locally. This coupling is impaired in spina bifida patient-derived organoids and conserved in the amniote embryo, identifying excitability as an organizing principle of epithelial morphogenesis.

## RESULTS

### Excitable neural tube morphogenesis in vitro

To test whether epithelial morphogenesis can operate as an excitable system, we focused on neural tube folding, a morphogenetic process that can be reconstituted with human pluripotent stem cells (PSCs). We established a human photopatterned neural tube organoid platform enabling reproducible control of tissue architecture together with live functional interrogation of calcium dynamics and local morphogenesis. GCaMP6-expressing human PSCs were seeded onto rectangular adhesive islands generated by UV-based protein photopatterning on PEG-SVA-passivated glass surfaces, enforcing spatial confinement and enabling defined organoid geometry (**Figure 1, A to C, Figure S1, A to C**). Upon neural induction in diluted extracellular matrix, organoids underwent progressive apical ZO-1 reorientation towards the centre of the micropattern, forming a closed epithelial lumen, as confirmed by dextran exclusion and three-dimensional reconstruction (**Figure S1, D to I)**. Following BMP4 exposure, organoids progressively developed neural folds and completed zippering into a closed NCAD^+^ neural tube-like structure with apical F-actin enrichment, surrounded by ECAD^+^ non-neural tissue (**Figure S1, J to L, N to P**). At the folding stage, immunostaining revealed a spatially organized architecture resembling anterior neurulation, with a medial NCAD^+^, PAX6^+^, OTX2^+^, and SOX2^+^ neuroepithelium flanked by ECAD^+^, TFAP2α^+^, and ISL1^+^ non-neural ectoderm, together with PAX3^+^ neural crest-like domains positioned at the neural fold boundaries (**Figure 1G and Figure S1M**). These features recapitulate key hallmarks of early human neurulation while providing direct optical access to multicellular calcium dynamics during tissue folding.

**Figure 1.**
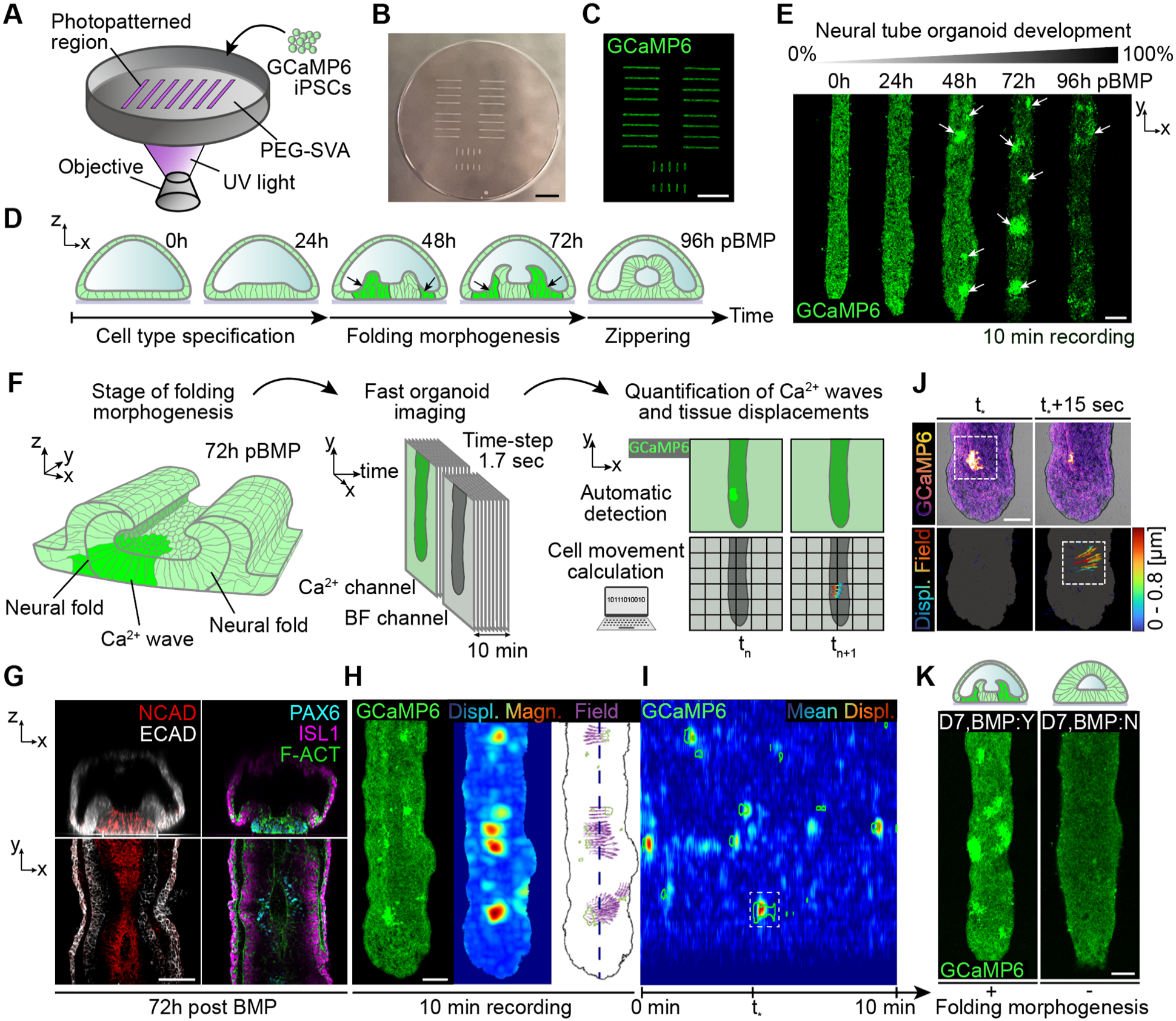
Multicellular calcium waves precede and coordinate local morphogenesis in human neural tube organoids. (**A**) Schematic of photopattern generation and human stem cell seeding. (**B-C**) Representative long and short GCaMP6 organoids cultured in a single well. (**D**) Overview of in vitro neural tube morphogenesis and emergence of multicellular calcium waves (black arrows). (**E**) Fast live imaging of the same organoid at distinct stages of neural tube morphogenesis. White arrows indicate detected calcium waves during each 10-minute recording. (**F**) Experimental scheme for independent detection and quantification of calcium waves and local tissue displacement. (**G**) Transverse and longitudinal sections showing neural (NCAD, PAX6) and non-neural (ECAD, ISL1) ectoderm identity during folding morphogenesis. (**H**) 10-minute projection of GCaMP6 imaging (left), maximal displacement magnitude (centre), and displacement field of local morphogenetic events (right). Individual calcium waves (green contours) spatially couple to distinct local morphogenetic events, with displacement vectors oriented towards the organoid midline (dashed line). (**I**) Kymograph of the organoid shown in H illustrating calcium waves (green contours) preceding local tissue movements (yellow/red displacements). Dashed box indicates the event shown in J. (**J**) Representative example of a local morphogenetic event preceded by a calcium wave. (**K**) 10-minute projection of GCaMP6 imaging comparing two human neural tube organoid protocols: a folding organoid model (left) and a non-folding organoid model (right). Experiments were performed in three independent biological replicates. Scale bars, 2000 μm (**C**, **D**); 100 μm (**E**, **G**, **H**, **J**, **K**).

Long-term organoid imaging showed progressive neural fold formation and tissue convergence over many hours, during which calcium waves were repeatedly observed at sites of active morphogenesis (**Figure S2, A to C**). Fast live imaging (1.7 s frame-to-frame interval) across distinct stages of in vitro neural tube morphogenesis revealed that spontaneous multicellular calcium waves emerged specifically during folding morphogenesis (**Figure 1D and E**). Calcium wave frequency was low during early tissue specification and after neural tube closure, but increased sharply during neural fold formation and convergence, peaking between 48 and 72 hours post-BMP4 (**Figure S2D**). These events were spatially restricted, recurrent, and predominantly initiating at emerging folding domains (**Figure S2E and Figure S3, A and B**).

To determine whether calcium activity was functionally linked to tissue morphogenesis, we developed an analysis pipeline combining rapid GCaMP6 imaging of organoids at the folding stage with concomitant but independent quantification of local tissue displacement from the corresponding brightfield channel (**Figure 1F**). Individual calcium waves were spatio-temporally coupled to discrete local morphogenetic events (LMEs) characterized by localized tissue displacements directed towards the organoid midline (**Figure 1H**). To exclude transient noise, LMEs were defined as regions exhibiting displacement magnitudes greater than 0.4 μm for at least 16 s. Kymograph analysis revealed that calcium waves consistently preceded the associated morphogenetic event by approximately 17 s (**Figure 1, I and J, Figure S2F and Video S1**), and displacement vectors showed a strong directional bias towards neural tube closure from both left and right neural folds (**Figure S2G**). This recurrent calcium activity, consisting of discrete transient waves that initiated locally, propagated across folding domains, returned to baseline, and were followed by spatially coupled tissue deformations, was characteristic of excitable morphogenetic dynamics. Notably, multicellular calcium waves were strongly enriched in BMP4-induced folding organoids compared with lumenized non-folding neural tube organoids generated under differentiation conditions that prevented folding morphogenesis (**Figure 1K and Figure S2, H and I**), indicating that calcium wave signalling is specifically associated with tissue folding rather than lumen formation alone. Together, these findings establish folding human neural tube organoids as an excitable morphogenetic system in which spontaneous multicellular calcium waves emerge specifically during neural fold formation and precede directional local tissue movements driving in vitro neural tube closure.

### Spatial domains of calcium-mechanics coupling

To determine whether multicellular calcium wave activity is associated with spatially organized cell states during folding morphogenesis, we leveraged the reproducible geometry of photopatterned neural tube organoids to perform spatial transcriptomics profiling at the folding stage (72 h post-BMP4) (**Figure 2A and Figure S3, C and D**). Unlike conventional self-organizing organoids, the defined medio-lateral architecture of this system enabled direct spatial mapping of gene expression across morphogenetic domains during active tissue folding, allowing calcium signalling and mechanical programmes to be resolved in relation to spatially organized ectodermal identities. Integration of this dataset with published human neural tube (NT) organoid and post-conception week 3 (PCW3) embryonic single-cell RNA-sequencing reference atlases^48,66^ identified two major populations corresponding to neural and non-neural ectoderm (**Figure 2B and Figure S3E**). Spatial transcriptomics profiles mapped reproducibly along a medio-lateral axis, with a medial CDH2/NCAD^+^, PAX6^+^, and SOX2^+^ neural domain surrounded by lateral CDH1/ECAD^+^, TFAP2A^+^, and KRT8^+^ non-neural ectoderm (**Figure 2, C to E and Figure S3, G to J**). Rostrocaudal identity analysis further indicated predominant anterior specification, consistent with forebrain/midbrain development (**Figure S3F**). These results demonstrated a reproducible neural-to-non-neural spatial organization during folding morphogenesis and enabled further spatial interrogation of locally coordinated calcium and mechanical gene programmes within a native morphogenetic context.

**Figure 2.**
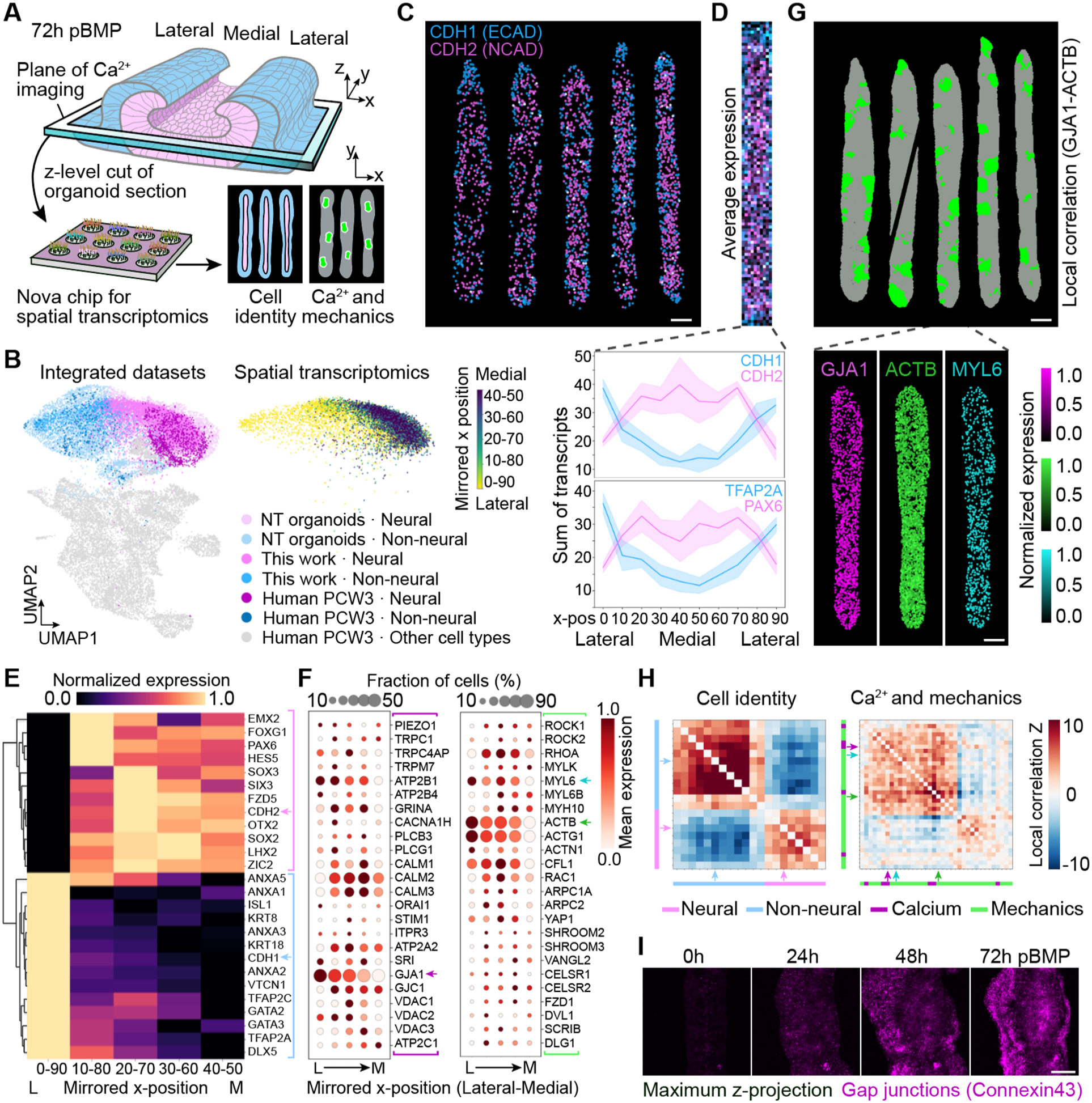
Spatial transcriptomics identifies calcium-active morphogenetic domains in folding neural tube organoids. (**A**) Schematic illustrating spatial transcriptomics analysis of photopatterned neural tube organoids at the folding morphogenesis stage. (**B**) Left, integration of this spatial transcriptomics dataset with published neural tube organoid and human post-conception week 3 (PCW3) single-cell RNA-sequencing datasets identifies neural (pink) and non-neural (blue) ectoderm populations. Shades indicate the dataset origin. Right, cells from this study are coloured according to their medio-lateral position. (**C**) Spatial distribution of CDH1/ECAD and CDH2/NCAD expression across five organoids reveals positional segregation of neural and non-neural identities. (**D**) Above, proto-organoid reference map showing averaged spatial expression of CDH2/NCAD (pink) and CDH1/ECAD (blue). Below, neural and non-neural markers identify a medial neural domain flanked by lateral non-neural ectoderm. The shading indicates s.e.m. and the centre line denotes the mean. (**E**) Heatmap of normalized gene expression across mirrored medio-lateral positions highlighting the spatial organization of cell identity markers. (**F**) Dot plot showing the spatial distribution of calcium signalling components (left) and actomyosin/morphogenetic regulators (right). (**G**) Above, local Pearson correlation map between GJA1 and ACTB showing the top 10% most correlated spatial spots. Below, normalized expression of GJA1, ACTB, and MYL6 in a representative organoid. (**H**) Hotspot local correlation matrices showing spatial association between calcium signalling and actomyosin/mechanical gene programmes. Neural and non-neural identity signatures are included as positive controls. Arrows indicate CDH1/ECAD (blue), CDH2/NCAD (pink), GJA1 (violet), ACTB (green), and MYL6 (cyan) within the identified modules. (**I**) Representative maximum z-projections of Connexin-43 (GJA1) protein expression showing enrichment of gap junctions during folding morphogenesis within the same organoid region. The experiment was performed in three independent biological replicates. Scale bars, 200 μm (**C**, **G**); 100 μm (**I**).

Spatial mapping of calcium signalling pathways and actomyosin regulators revealed locally organized calcium and mechanical programmes during folding morphogenesis, including gap junction components (GJA1, GJC1), intracellular calcium regulators (ITPR3, PIEZO1, ATP2A2, ATP2B1/4, ORAI1 and CALM1-3), and actomyosin effectors (ACTB, MYL6, MYH10 and RHOA) (**Figure 2F and Figure S3L**). In contrast to neural and non-neural identity signatures, calcium signalling and mechanical gene programmes did not exhibit strong medio-lateral segregation across the organoid axis (**Figure S3, K and L**), suggesting that these programmes are not primarily defined by neural versus non-neural cell identity. Despite this lack of global positional bias, local spatial correlation analysis identified highly correlated calcium-mechanical regions within folding organoids, including strong local spatial associations between GJA1 and ACTB or MYL6 (**Figure 2G and Figure S3P**). Hotspot analysis recovered the expected neural and non-neural identity modules and revealed a robust spatial coupling between calcium signalling and mechanical gene programmes, exceeding correlations observed in shuffled-position and expression-matched control datasets (**Figure 2H and Figure S3, M to O**). Consistent with the spatial transcriptomics results, live organoid imaging showed that Connexin-43 (GJA1) protein expression increased during folding morphogenesis and was enriched in the same z-plane where multicellular calcium waves were recorded, coinciding with stages of peak calcium wave activity (**Figure 2I and Figure S3Q**).

Together, these findings identify a locally coordinated calcium-mechanical programme that emerges during folding morphogenesis and cannot be explained solely by neural versus non-neural cell identity, revealing multicellular calcium activity as a defining feature of morphogenetically active ectodermal domains.

### Calcium waves drive local morphogenesis

Having identified a spatially coordinated calcium-mechanical programme associated with folding morphogenesis, we next asked whether this machinery functionally drives the local morphogenetic events coupled to multicellular calcium waves. We systematically perturbed candidate mechanisms involved in calcium wave initiation, propagation, and downstream force generation, including IP_3_R-mediated calcium release from endoplasmic reticulum stores, gap junction communication, mechanosensitive Piezo/TRPC channels, and actomyosin contractility (**Figure 3A**).

**Figure 3.**
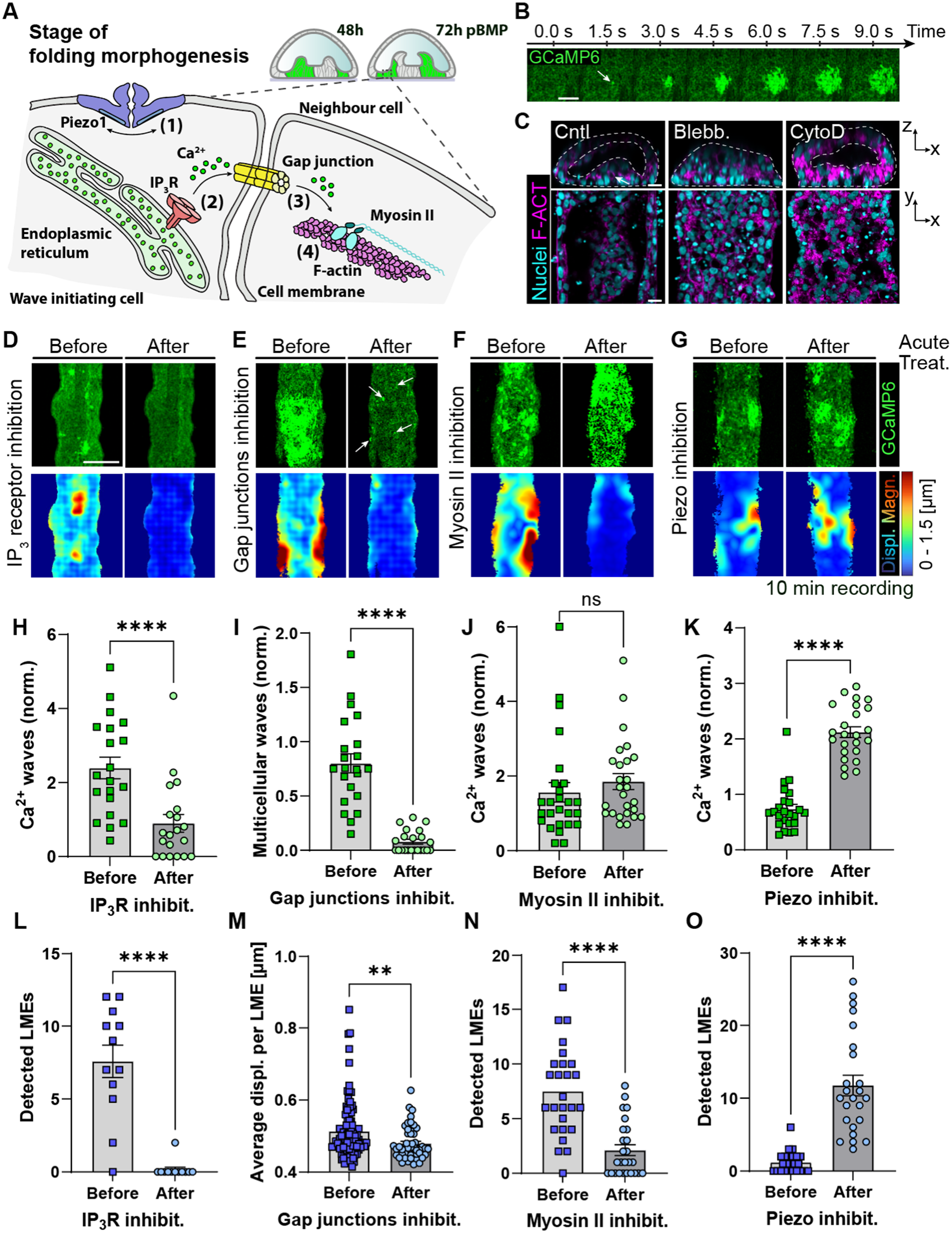
Calcium wave propagation triggers actomyosin-dependent local morphogenetic events. (**A**) Schematic of calcium wave initiation and propagation during neural tube organoid folding, involving intracellular calcium release, intercellular propagation through gap junctions, and downstream activation of actomyosin contractility. Piezo-mediated mechanosensitive channel activity is included as a potential regulator of calcium wave dynamics. (**B**) Representative GCaMP6 time series showing initiation and propagation of a multicellular calcium wave. (**C**) Representative sections of control and mechanics-perturbed organoids (blebbistatin or cytochalasin D) showing F-actin organization (magenta), nuclei (cyan), and altered lumen morphology. (**D-G**) Representative 10-minute projections of GCaMP6 activity (top) and displacement magnitude (bottom) in the same organoids before and after acute perturbations: IP₃ receptor inhibition (**D**), gap junction inhibition (**E**), Myosin II inhibition (**F**), and Piezo inhibition (**G**). (**H-K**) Quantification of calcium activity, including Ca²⁺ wave frequency (**H**,**J**,**K**) and multicellular wave occurrence (**I**) before and after perturbations. (**L-O**) Quantification of local morphogenetic events (LMEs) (**L**,**N**,**O**) and mean displacement per LME (**M**) following the same perturbations. All data are mean ± s.e.m. from three independent biological replicates. For panels **H-L** and **N-O**, each symbol represents one organoid; for panel **M**, each symbol represents one LME. Quantifications comprise n = 20 (2APB), 22 (CBX), 26 (blebbistatin) and 24 (GsMTx4) treated organoids. Statistical significance was assessed using paired t-tests (**H-L**, **N-O**) and unpaired t-test (**M**). \*\**P* < 0.01, \*\*\*\**P* < 0.0001. Scale bars, 50 μm (**B**); 20 μm (**C**); 200 μm (**D**).

High-temporal-resolution live imaging showed that calcium waves originated from individual cells and propagated across neighbouring cells as coordinated multicellular waves, consistent with an excitable epithelial tissue (**Figure 3B and Figure S4A**). Long-term inhibition of actomyosin regulators disrupted neural fold architecture, and produced abnormal tissue morphologies, including defective apical F-actin organization and impaired tissue folding at 96 h post-BMP4, indicating that force-generating machinery is required for proper neural tube closure in organoids (**Figure 3C and Figure S4B**). This prompted us to test whether these large-scale morphological defects arise from disruption of the rapid local morphogenetic events associated with multicellular calcium waves.

Acute inhibition of IP_3_R-dependent calcium release using 2APB rapidly reduced overall calcium wave frequency together with the number of detected local morphogenetic events (LMEs) associated with tissue displacement (**Figure 3D, H, and L and Figure S4, C and D**). Calcium activity recovered after washout of 2APB and exceeded baseline levels, revealing that the effect was reversible and consistent with continued accumulation of intracellular calcium stores during IP_3_R inhibition (**Figure S4D**). These findings supported a causal association between intracellular calcium release and local morphogenetic event generation.

Gap junction inhibition with carbenoxolone similarly resulted in a strong loss of multicellular calcium waves and markedly reduced LMEs (**Figure 3, E and I and Figure S4, E to I**). Before inhibition, calcium activity occurred as a mixture of isolated single-cell flashes and multicellular waves, whereas carbenoxolone strongly shifted this balance towards single-cell events, suggesting that waves that would normally propagate across multiple cells were converted into isolated flashes (**Figure S4, E and G**). These results demonstrate that intercellular propagation depends on gap junction-mediated coupling rather than independent calcium initiation. Although single-cell calcium flashes could still trigger individual LMEs, the average tissue displacement per event was significantly reduced following gap junction inhibition (**Figure 3M**), suggesting that coordinated multicellular propagation amplifies morphogenetic deformation. Together, these findings identify intercellular calcium wave propagation as a mechanism that increases the mechanical output of local morphogenetic events.

To determine whether calcium waves are translated into tissue deformation through actomyosin-dependent force generation, we acutely inhibited three major components of this contractile machinery: Myosin II activity using blebbistatin (**Figure 3F, J and N**), F-actin polymerization using cytochalasin D (**Figure S4, J to L**), and ROCK-dependent contractility using Y-27632 (**Figure S4, J to L**). Interestingly, across these perturbations, multicellular calcium wave activity was largely preserved, whereas the number of detected LMEs was strongly reduced, revealing that calcium waves function upstream of actomyosin contractility and must be mechanically transduced to generate local tissue deformation. Because spatial transcriptomics identified mechanochannel-associated genes including PIEZO1 and TRPC1, we next tested whether these mechanosensitive calcium components contribute to calcium wave regulation. Surprisingly, acute inhibition of Piezo and TRPC channels using GsMTx4 increased rather than suppressed multicellular calcium wave frequency together with the number of detected LMEs (**Figure 3G, K, O**), indicating that mechanosensitive signalling modulates spontaneous wave activity. Instead of being required for initiating the wave cascade, these results suggest that mechanosensitive regulators contribute to controlling the timing and frequency of spontaneous wave generation. Together, these findings demonstrate that multicellular calcium waves are not merely correlated with folding morphogenesis but functionally drive local neural fold remodelling through a coordinated calcium-mechanical programme in which calcium release and intercellular propagation trigger actomyosin-dependent tissue deformation, while mechanosensitive regulators modulate wave onset dynamics.

### Bioengineered control of morphogenesis

Having established that spontaneous multicellular calcium waves are necessary for local morphogenetic events during neural tube folding, we next asked whether localized calcium signalling is also sufficient to trigger tissue deformation. To directly manipulate calcium dynamics independently of endogenous wave initiation, we implemented a bioengineered optochemical approach based on intracellular Ca²⁺ cages, enabling both suppression of spontaneous calcium activity and spatially controlled local calcium release during in vitro folding morphogenesis (**Figure 4, A to D**). Global loading of Ca²⁺ cages robustly suppressed spontaneous multicellular calcium waves in folding organoids, resulting in a marked reduction in overall calcium activity within the same organoid before and after treatment (**Figure 4, A to C**). This acute inhibition confirmed that spontaneous calcium waves depend on intracellular calcium mobilization and provided an experimental framework for controlled reactivation of local calcium signalling. We next used focal UV illumination to locally uncage Ca²⁺ within defined regions of the folding organoids and tested whether spatially restricted calcium release was sufficient to induce morphogenetic responses (**Figure 4D**). Local uncaging triggered confined calcium activation followed by rapid local tissue displacement with displacement vectors directed towards the organoid midline, recapitulating the endogenous local morphogenetic events associated with spontaneous multicellular calcium waves (**Figure 4E and Figure S5A**). These results demonstrate that localized calcium activation is sufficient to instruct spatially organized tissue deformation within a dynamically responsive epithelial system. Increasing the size of the stimulated region progressively increased the magnitude of tissue displacement (**Figure 4, G and H and Figure S5, B to D**), altogether establishing that localized calcium signalling is not only necessary but also sufficient to drive local morphogenesis, and that its mechanical output scales with the spatial extent of calcium activation.

**Figure 4.**
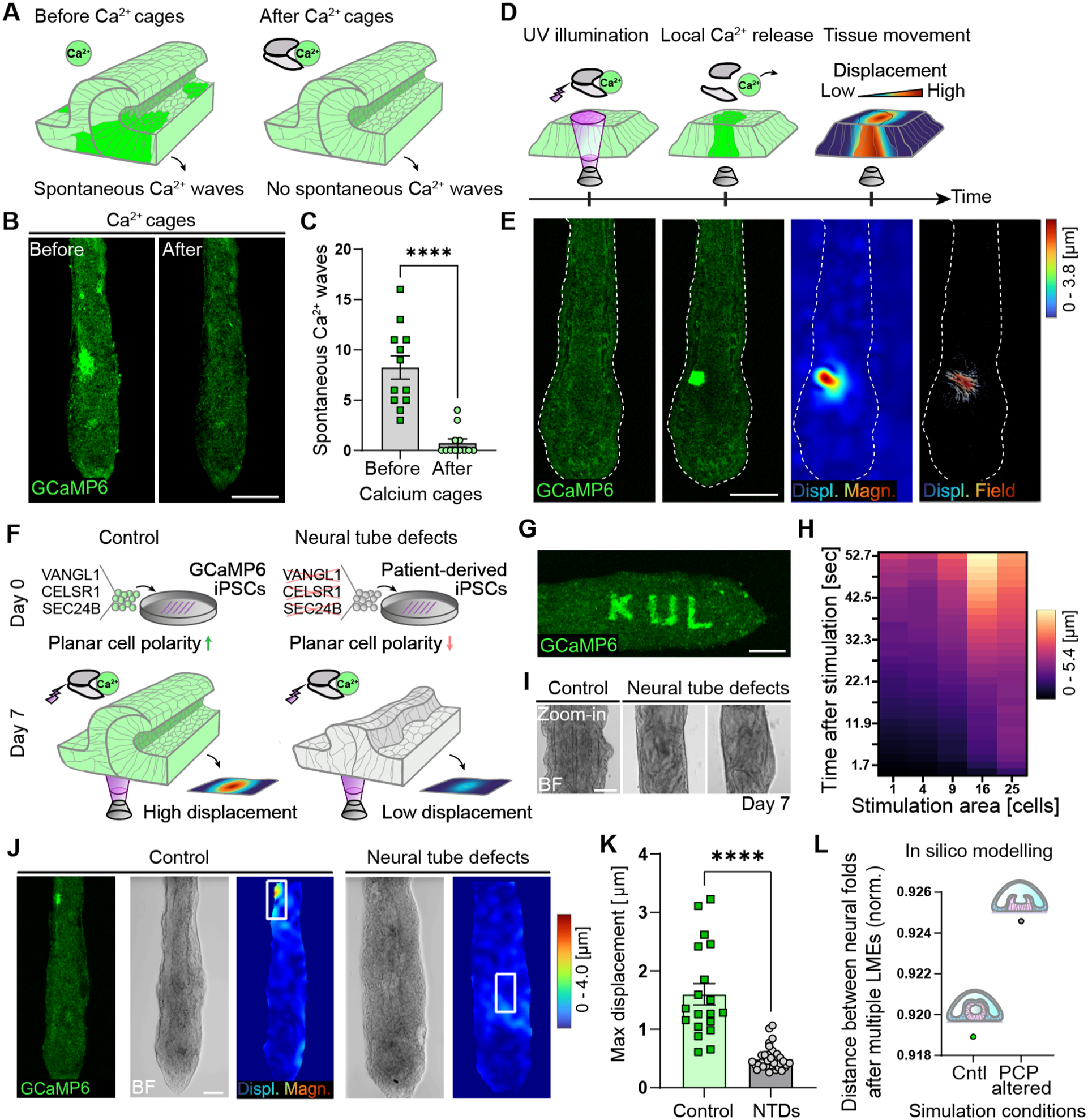
Extrinsic control of calcium waves reveals impaired local morphogenesis in neural tube defect organoids. (**A**) Schematic of Ca²⁺ cage-mediated suppression of spontaneous multicellular calcium waves in neural tube organoids. (**B**) Representative 10-minute GCaMP6 projections before and after Ca²⁺ cage treatment in the same organoid. (**C**) Quantification of spontaneous Ca²⁺ waves detected before and after Ca²⁺ cage treatment. (**D**) Schematic of local light-based Ca²⁺ uncaging to trigger spatially confined calcium release and tissue displacement. (**E**) Representative GCaMP6 imaging and corresponding displacement magnitude and displacement field following local Ca²⁺ uncaging. (**F**) Experimental strategy comparing control organoids and neural tube defect (NTD) organoids derived from a spina bifida patient carrying mutations in three planar cell polarity (PCP) pathway genes. (**G**) Representative GCaMP6 imaging showing spatially confined Ca²⁺ activation following patterned local stimulation. (**H**) Heatmap showing displacement magnitude as a function of stimulation area and time after stimulation. (**I**) Representative brightfield images of control and NTD organoids at the folding stage, showing abnormal neural fold morphology. (**J**) Representative GCaMP6 imaging, brightfield images, and displacement magnitude maps in control and NTD organoids following local stimulation. (**K**) Quantification of maximal displacement in control and NTD organoids following local Ca²⁺ uncaging. (**L**) In silico modelling of calcium-mechanical coupling showing reduced neural fold convergence following repeated calcium wave-associated local morphogenetic events under altered planar cell polarity conditions. For panels C and K, each symbol represents one organoid. Data are mean ± s.e.m. from three independent biological replicates comprising n = 12 organoids (**C**), 19 control organoids (**K**) and 25 NTD organoids (**K**). Statistical significance was assessed using a paired two-tailed t-test (**C**) and an unpaired two-tailed t-test with Welch’s correction (**K**). \*\*\*\**P* < 0.0001. Scale bars, 200 μm (**B**, **E**); 100 μm (**G**, **I**, **J**).

We next asked whether this bioengineered calcium activation strategy could reveal functional defects in disease-associated organoids. We generated patient-derived neural tube defect (NTD) organoids from a spina bifida patient carrying mutations in multiple planar cell polarity (PCP) pathway genes, including VANGL1, CELSR1, and SEC24B (**Figure 4F**). Compared with control organoids at the same developmental stage, NTD organoids exhibited abnormal neural fold architecture and defective folding morphology (**Figure 4I and Figure S5E**). Following identical local Ca²⁺ uncaging, control organoids generated robust local tissue deformation, whereas NTD organoids showed markedly reduced displacement responses (**Figure 4, J and K and Figure S5F**). These findings indicate that defective morphogenesis in NTD organoids does not arise from failure of local calcium release itself, but rather from impaired mechanical transduction of local calcium signals into coherent tissue displacement.

To understand how repeated isotropic calcium wave-associated morphogenetic events are translated into directional neural fold convergence at the tissue scale, we developed an in silico model based on the measured 72 h post-BMP4 organoid geometry (**Figure S6, A and B**). Local isotropic calcium wave-associated morphogenetic events were represented as spatially confined active deformations implemented through changes in the thermal expansion coefficient. Simulation of a single isotropic deformation event, representing the localized mechanical response coupled to a calcium wave, resulted in neural fold displacement towards the midline, reproducing the directional bias observed experimentally (**Figure S6C and Figure S2G**). Simulations further showed that both the direction and magnitude of neural fold displacement depended on the medio-lateral position of the local event, with maximal midline-directed displacement arising from active deformations initiated at intermediate-to-medial positions (**Figure S6, D and E**). We next modelled how disrupted PCP-dependent tissue organization influences tissue-scale morphogenesis by introducing mechanically heterogeneous responsive elements at localized apical domains (**Figure S6F**). These perturbed conditions led to reduced neural fold convergence, consistent with impaired conversion of local calcium-triggered morphogenetic events into coherent midline-directed movement in NTD organoids (**Figure 4L**). Additional simulations showed that tissue stiffness ratios between neuroectoderm and non-neural ectoderm, folding-stage geometry, and localized actin enrichment at lateral hinge points further modulated the cumulative effect of repeated calcium wave-associated deformations on neural tube closure (**Figure S6, G to M**), supporting a model in which PCP-dependent tissue organization biases local calcium-induced deformations towards directional neural fold convergence.

Together, these results demonstrate that localized calcium signalling is sufficient to trigger local morphogenetic events, that patient-derived NTD organoids exhibit impaired mechanical conversion of local stimulation into coherent tissue displacement, and that repeated isotropic calcium wave-associated deformations can drive directional neural fold convergence in silico when embedded within a properly organized mechanical tissue context. These findings establish multicellular calcium waves as instructive and mechanically integrated drivers of neural tube closure rather than merely passive correlates of tissue folding.

### In vivo calcium waves precede local morphogenesis

To determine whether the calcium-mechanical coupling identified in human neural tube organoids also operates during amniote neurulation in vivo, we performed simultaneous live calcium imaging and fast brightfield recording during posterior neural tube closure in developing chick embryos (**Figure 5A**). Using the fluorescent calcium indicator Calbryte, we observed recurrent multicellular calcium waves within the posterior neural folds during active closure stages, appearing as discrete local calcium initiation events that propagated across neighbouring cells and resembling the spontaneous calcium activity observed in vitro (**Figure 5B, Figure S7C and Video S2**). High-temporal-resolution live imaging further revealed both individual and simultaneous multicellular calcium waves at opposing neural folds (**Figure 5C, Figure S7C and Video S3**). Calcium waves were followed by fast localized tissue movements directed towards neural tube closure, with displacement vectors oriented towards the midline, confirming rapid local tissue deformation at the corresponding neural folds (**Figure 5, D to G**). Thus, as observed in organoids, calcium waves in vivo were associated with discrete local tissue deformations that promoted neural fold convergence. Temporal quantification demonstrated that calcium waves consistently preceded the associated local morphogenetic events in vivo (**Figure 5E**). On average, tissue displacement occurred approximately 13 seconds after calcium wave initiation, a delay slightly shorter than, but on the same seconds timescale as, that observed in vitro (approximately 17 s; **Figure 5F and Figure S2F**). This conserved seconds-scale coupling supports a shared mechanism in which multicellular calcium waves act upstream of force-generating tissue deformation during neural tube morphogenesis.

**Figure 5.**
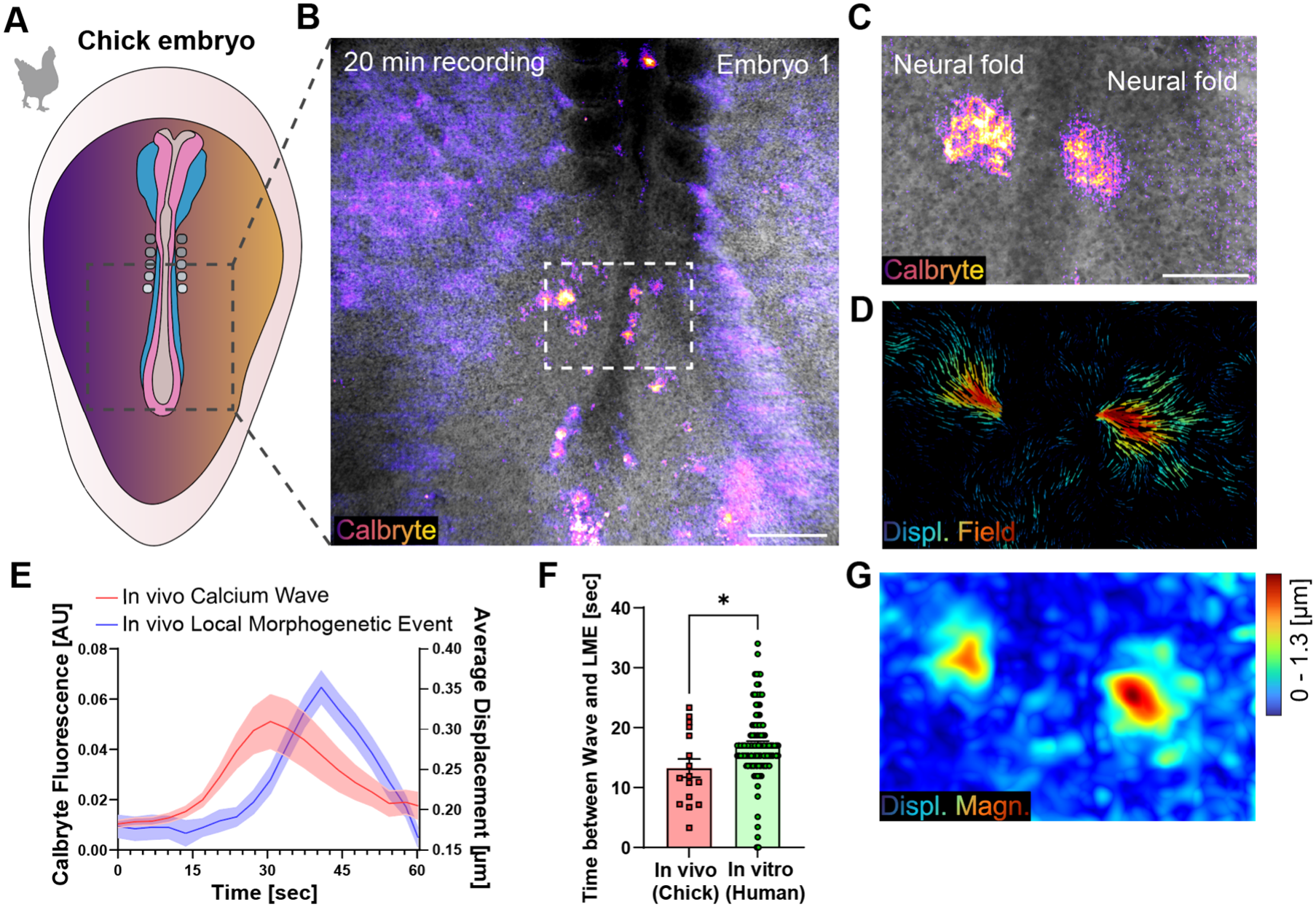
In vivo calcium waves precede local morphogenetic events during amniote neural tube closure. (**A**) Schematic of the chick embryo during neural tube morphogenesis showing the region selected for simultaneous live calcium imaging and fast brightfield recording. (**B**) Representative brightfield image overlaid with a 20-minute maximal Calbryte projection showing multicellular calcium waves during posterior neural tube closure in chick embryos. Dashed box indicates the region shown in panel C. (**C**) Representative example of two calcium waves occurring simultaneously at opposing neural folds. (**D**) Corresponding displacement field showing local tissue movements following the calcium wave events in C, with displacement vectors oriented towards neural tube closure. (**E**) Temporal quantification of calcium signal intensity (red) and local tissue displacement (blue) showing calcium waves preceding local morphogenetic events in vivo. The centre line denotes the mean and the shading indicates s.e.m. (**F**) Quantification of the time interval between calcium wave peak and the associated local morphogenetic event (LME) in chick embryos (n = 16 events) and human organoids (n = 110 events). Statistical significance was assessed using an unpaired two-tailed t-test with Welch’s correction. \**P* = 0.0258. (**G**) Corresponding displacement magnitude map for the events shown in C and D. Scale bars, 200 μm (**B**); 100 μm (**C, D, G**).

Calcium wave frequency peaked during intermediate stages of rhombocervical and posterior neural tube closure, corresponding to the period of most active fold convergence (**Figure S7D**), indicating that excitable calcium activity is developmentally regulated during neurulation. To determine whether this behaviour extends along the embryonic axis, we also performed live calcium imaging in the anterior neural folds of chick embryos (**Figure S7, A and B**). These recordings revealed similarly discrete calcium wave initiation sites followed by local multicellular propagation across the anterior neural folds, demonstrating that excitable calcium activity is not restricted to posterior closure regions but is a broader feature of neural tube morphogenesis along the rostrocaudal axis. Together, these results demonstrate that multicellular calcium waves are not unique to human neural tube organoids but represent a conserved feature of amniote neural tube morphogenesis in vivo. In both systems, localized calcium waves precede and initiate local morphogenetic events directed towards neural fold convergence, supporting a model in which neural tube closure operates as an excitable morphogenetic process driven by multicellular calcium waves.

## DISCUSSION

Embryonic morphogenesis is generally understood as a continuous process, in which gradual changes in cell shape and tissue mechanics progressively transform tissue architecture^1^. Neural tube closure in particular has classically been viewed as a mechanically driven process in which coordinated cell shape changes generate progressive tissue bending and fusion^32,33^. Our findings reveal instead that epithelial folding can operate as an excitable system: during neural tube morphogenesis, spontaneous multicellular calcium waves function as instructive triggers of discrete, seconds-scale local deformations, and closure emerges from the repeated accumulation of these events into directional neural fold convergence. Multicellular calcium activity acts upstream of actomyosin-driven force generation, positioning epithelial excitability as an organizing principle that links local, stochastic signalling events to reproducible tissue-scale shape change.

Although calcium signalling has been associated with neural tube development, its role in morphogenesis has remained largely correlative, with studies showing that pharmacological inhibition of calcium channels disrupts neural tube closure^35–37,43^, calcium transients occur during neural fold formation^45,46^, and intracellular calcium flashes can trigger apical actomyosin contractions during epithelial bending^44^. Multicellular calcium activity has also been observed in non-amniote systems such as Xenopus embryos, supporting a broader role for calcium in morphogenesis^44,45^. However, previous live imaging studies in amphibian, avian and mammalian embryos typically acquired non-calcium imaging channels at minute-scale intervals^29–31^, likely precluding direct observation of the rapid local morphogenetic events resolved here. By combining high-speed dual-channel imaging with independent quantification of tissue displacement, we establish multicellular calcium waves as spatially instructive signals that organize the timing and position of neural fold remodelling rather than merely regulating cell contractility.

Mechanistically, our perturbation experiments define an IP_3_R-gap junction-actomyosin-Piezo/TRPC circuit that recapitulates the core features of an excitable epithelial system. IP_3_R inhibition suppressed both calcium waves and local morphogenetic events, whereas gap junction blockade converted multicellular waves into isolated single-cell flashes and markedly reduced tissue displacement. These findings suggest that coordinated intercellular propagation amplifies morphogenetic output and indicate that the neuroepithelium operates in an intercellular-coupling-dominated regime in which propagation range is determined primarily by tissue connectivity, consistent with emergent collective dynamics characteristic of excitable media. The identified IP_3_R-gap junction architecture is consistent with mechanisms underlying intercellular calcium wave propagation in regenerating and wounded epithelia^19,67^, as well as in excitable cardiac tissue^22^. In contrast, inhibition of Myosin II, F-actin polymerization, or ROCK activity preserved calcium activity while abrogating tissue deformation, demonstrating that actomyosin contractility operates downstream of calcium signalling. Increased wave frequency following mechanochannel inhibition further indicated that mechanosensitive signalling contributes to the regulation of spontaneous wave activity and to the excitable dynamics of the system^67^. Together with the ability of localized optochemical calcium activation to causally induce morphogenetic deformation within a dynamically responsive epithelial system, these findings identify spontaneous initiation, intercellular propagation, recurrence and mechanochemical coupling as emergent features of excitable calcium-mechanical morphogenesis during neurulation. Canonical excitable media are further defined by an activation threshold and a refractory period following each event^7^. Direct measurement of activation thresholds and refractory periods at the single-cell level will be required to determine the extent to which neural tube morphogenesis fulfils all formal criteria of an excitable medium, but our data support a model in which calcium signalling and mechanical programmes are dynamically coupled through excitable dynamics.

In a broader context, our findings suggests that excitable dynamics operate across a hierarchy of scales during morphogenesis. At the subcellular scale, coupled Rho-actin activator-inhibitor circuits make the cell cortex an excitable medium^13^ and generate the pulsed contractions that drive apical constriction, junction remodelling and dorsal closure^3–5^. At the cellular scale, cell-autonomous calcium flashes elicit pulsed apical actomyosin contractions in the *Xenopus* neural plate^44,45^. At the tissue scale, propagating ERK waves orient collective migration and pace regeneration^14–16^, oscillatory and excitable signalling underlies somite segmentation and axial elongation^17,18^, intercellular calcium waves coordinate actomyosin contraction to pattern the *Drosophila* eye^25^ and promote cell extrusion^27^, and mechanotransduction synchronizes oscillating cell contractions in the *Drosophila* amnioserosa^68^. Multicellular calcium waves, as identified here, provide a layer that operates between these scales, recruiting cell-intrinsic contractile machinery into coordinated multicellular deformation events. We propose that excitability confers specific advantages on morphogenesis. First, a threshold filters molecular noise while permitting rapid, stereotyped local responses. Second, propagation through gap junctions coordinates groups of cells without requiring long-range gradients. Third, the rate of morphogenesis can be tuned by modulating event frequency rather than force magnitude, as suggested by the concomitant increase in calcium wave and local morphogenetic event frequencies following mechanosensitive channel inhibition. Mechanosensitive regulation of wave initiation further raises the possibility of mechanochemical feedback^69^, in which deformations generated by one event set the conditions for subsequent events. These considerations predict that other epithelial folding and invagination events, such as placode invagination, optic cup formation or gut tube folding, may rely on similar excitable calcium-mechanical coupling, a hypothesis that the high-speed dual-channel imaging and displacement analysis developed here now make directly testable.

Our findings further uncover a disease-relevant failure mode of neurulation in which calcium signalling remains preserved while mechanical transduction becomes uncoupled. Following identical local calcium uncaging conditions, patient-derived spina bifida organoids carrying mutations in planar cell polarity (PCP) pathway genes^57,70^ exhibited markedly reduced tissue displacement despite preserved calcium activation, indicating that defective morphogenesis arises from impaired conversion of calcium signalling into coherent mechanical deformation rather than loss of calcium activity itself. This reframes neural tube defects not simply as consequences of altered PCP signalling^71,72^, but as failures of calcium-mechanical integration at the tissue scale. Notably, maternal exposure to antiepileptic drugs, several of which act on ion channels to dampen cellular excitability, is an established risk factor for major congenital malformations including neural tube defects^73^, and NMDA receptor signalling has been implicated in antiepileptic drug-induced neural tube defects^42^. Whether perturbation of morphogenetic excitability contributes to such teratogenic effects represents an important question for future work.

Computational modelling further demonstrated that tissue mechanical organization is required to translate local isotropic calcium wave-associated deformations into directional neural fold convergence. Simulations incorporating perturbations in tissue mechanical properties at spatially defined apical regions reduced cumulative neural fold closure, indicating that PCP-dependent tissue organization contributes to how local calcium-driven deformations are converted into coherent tissue-scale morphogenesis. Additional simulations revealed that the stiffness ratio between neural and non-neural ectoderm and localized actin enrichment at lateral hinge points further modulate this conversion, identifying tissue architecture as a critical determinant of how local excitable events are integrated into large-scale tissue morphogenesis. These results suggest that geometry is not merely a passive boundary condition but an active determinant of where calcium-mechanical excitability is translated into coordinated neural tube closure.

Our study also highlights the power of human organoid systems to reveal developmental mechanisms that remain difficult to address directly in vivo. Resolving causal calcium-mechanical coupling required simultaneous high-speed imaging of calcium signalling and tissue deformation together with acute local perturbation at sub-minute temporal resolution, an approach that remains technically challenging in mammalian embryos. Crucially, independent quantification of calcium activity and tissue displacement established the temporal ordering between signalling and mechanics without relying on the calcium imaging channel itself. Photopatterned organoids enabled this through geometric control, live functional imaging and optochemical manipulation, and by isolating epithelial-intrinsic calcium-mechanical coupling, they further showed that multicellular excitable behaviour emerges independently of medial hinge-point invagination. Rather than functioning solely as a simplified model of known biology, this system acted as a discovery platform that uncovered a conserved mechanism subsequently validated in chick embryos.

In summary, our study demonstrates that human neural tube morphogenesis operates as an excitable epithelial system in which multicellular calcium waves drive local tissue deformation. Using photopatterned human neural tube organoids combined with high-temporal-resolution live imaging, we identified a locally coordinated calcium-mechanical programme that governs morphogenesis and showed that disruption of this coupling impairs coherent fold remodelling in patient-derived spina bifida organoids. High-speed live imaging in chick embryos demonstrated that analogous multicellular calcium waves precede local morphogenetic events in vivo, extending these findings from human organoids to amniote neurulation. More broadly, the failure mode identified here, in which excitable signalling is preserved but mechanical transduction is uncoupled, raises the possibility that defective calcium-mechanical integration contributes to a wider spectrum of congenital malformations in which upstream signalling remains intact yet coordinated tissue deformation fails. Together, these results suggest that embryonic epithelia are not merely passive substrates of slowly accumulating forces, but can behave as excitable media in which tissue shape emerges from the integration of discrete, propagating events.

## LIMITATIONS OF THE STUDY

Our reductionist organoid system lacks anteroposterior axial patterning, notochord-derived ventral cell fates and surrounding mesoderm, and therefore isolates epithelial-intrinsic contributions to neural tube morphogenesis. Pharmacological inhibitors such as 2APB, carbenoxolone and GsMTx4 have known off-target activities; although acute, reversible and within-organoid comparisons mitigate this concern, genetic or optogenetic manipulation of individual pathway components will be needed to resolve their specific contributions. Disease modelling relied on organoids derived from a single spina bifida patient carrying variants in several planar cell polarity genes, and isogenic correction will be required to attribute the uncoupling phenotype to specific variants. In vivo validation was performed in chick embryos using a chemical calcium indicator; extending these observations to mammalian embryos and to other morphogenetic contexts will be needed to establish the generality of excitable epithelial morphogenesis. Finally, whether neural tube morphogenesis fulfils all formal criteria of an excitable medium remains to be determined.

## Supplementary Figures

**Figure S1.**
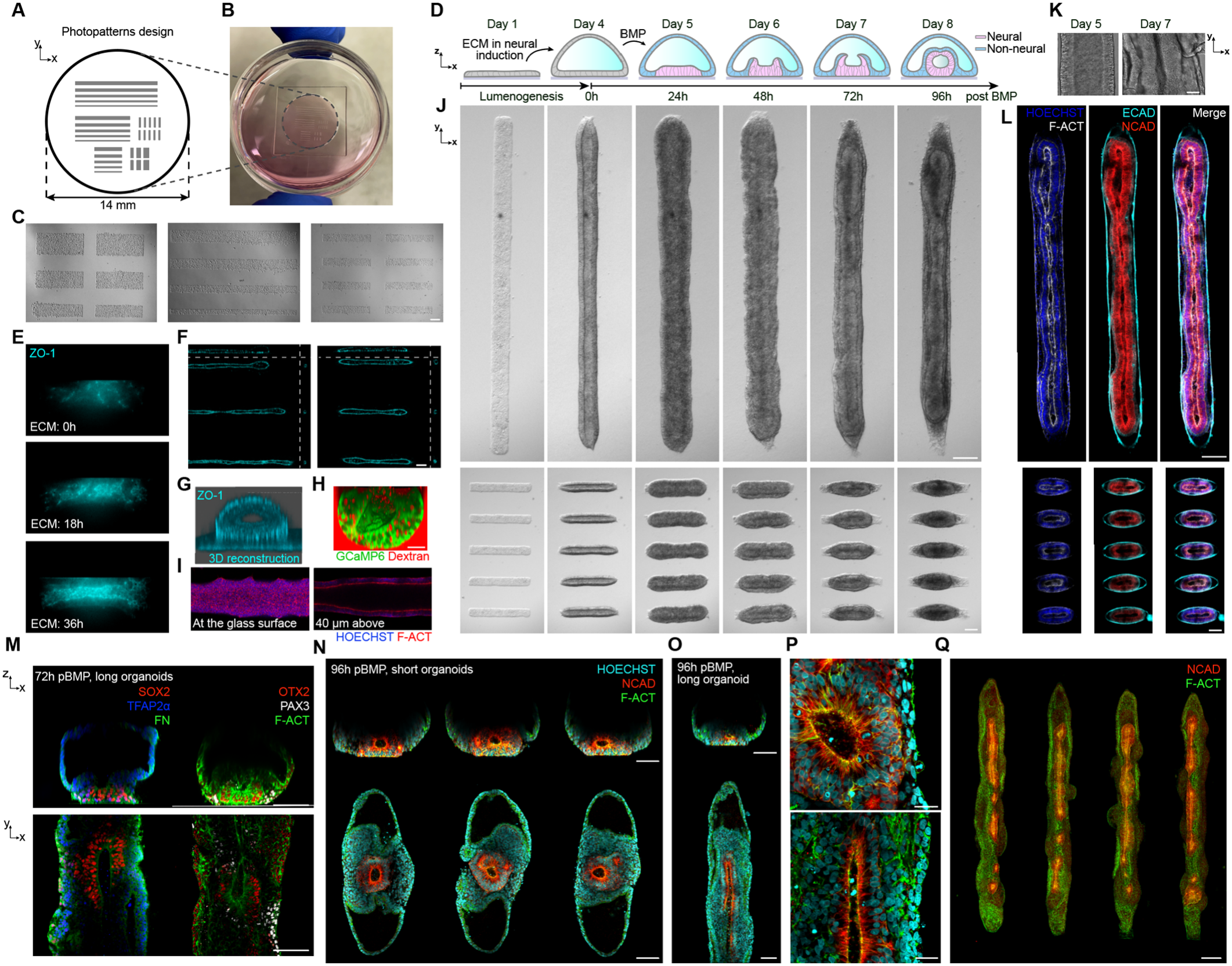
Photopatterned human organoids reproducibly undergo folding morphogenesis and in vitro neural tube closure. (**A**) Schematic of photopattern designs with defined widths and lengths used to generate short and long human neural tube organoids across multiple geometries. (**B**) Representative image of a glass-bottom well showing photopatterned human organoids cultured in parallel within a single well. (**C**) Representative brightfield images from a single well showing stem cell colonies seeded on short (left) and long (centre) photopattern geometries of varying widths, as well as parallel multi-pattern configurations (right). (**D**) Schematic summary of neural tube organoid development from neural induction in diluted extracellular matrix (ECM) to lumen formation and folding morphogenesis, with progressive emergence of neural (pink) and non-neural/amniotic (blue) domains. (**E**) Representative live imaging of ZO-1 showing progressive apical reorientation towards the centre of the micropattern during early organoid development, leading to lumen formation. (**F**) Representative longitudinal and transverse views of lumenized long (left) and short (right) organoids showing apical ZO-1 localization. (**G**) Three-dimensional reconstruction of the apical lumen structure. (**H**) Representative GCaMP6 imaging with dextran exclusion confirming formation of a closed epithelial lumen. (**I**) Representative confocal imaging showing the apical lumen position relative to the glass surface. (**J**) Brightfield time course showing development of long (top) and short (bottom) organoids from neural induction to folding morphogenesis and neural tube closure. (**K**) Brightfield images showing progression from early tissue thickening (day 5) to neural fold emergence during folding morphogenesis (day 7). (**L**) Representative longitudinal views of long (top) and short (bottom) organoids from panel J stained for nuclei, F-ACT, NCAD, and ECAD, showing the neural tube surrounded by non-neural ectoderm following in vitro neural tube closure. (**M**) Representative transverse (top) and longitudinal (bottom) sections showing neural fold organization (FN and F-ACT), together with neural (SOX2, OTX2), non-neural (TFAP2α), and neural crest (PAX3) identities during folding morphogenesis (72 h post-BMP4). (**N-O**) Representative transverse (top) and longitudinal (bottom) sections of short organoids (N) and a long organoid (O) at 96 h post-BMP4 showing closed neural tube-like structures marked by NCAD. (**P**) Higher-magnification longitudinal views showing apical F-ACT and NCAD enrichment in short (top) and long (bottom) photopatterned neural tube organoids. (**Q**) Representative maximum z-projection of long neural tube organoids at 96 h post-BMP4 showing reproducible neural tube morphology. Scale bars, 200 μm (**C**, **J**, **L**, **O**, **Q**); 100 μm (**F**, **M**, **N**); 30 μm (**H**, **P**); 50 μm (**K**).

**Figure S2.**
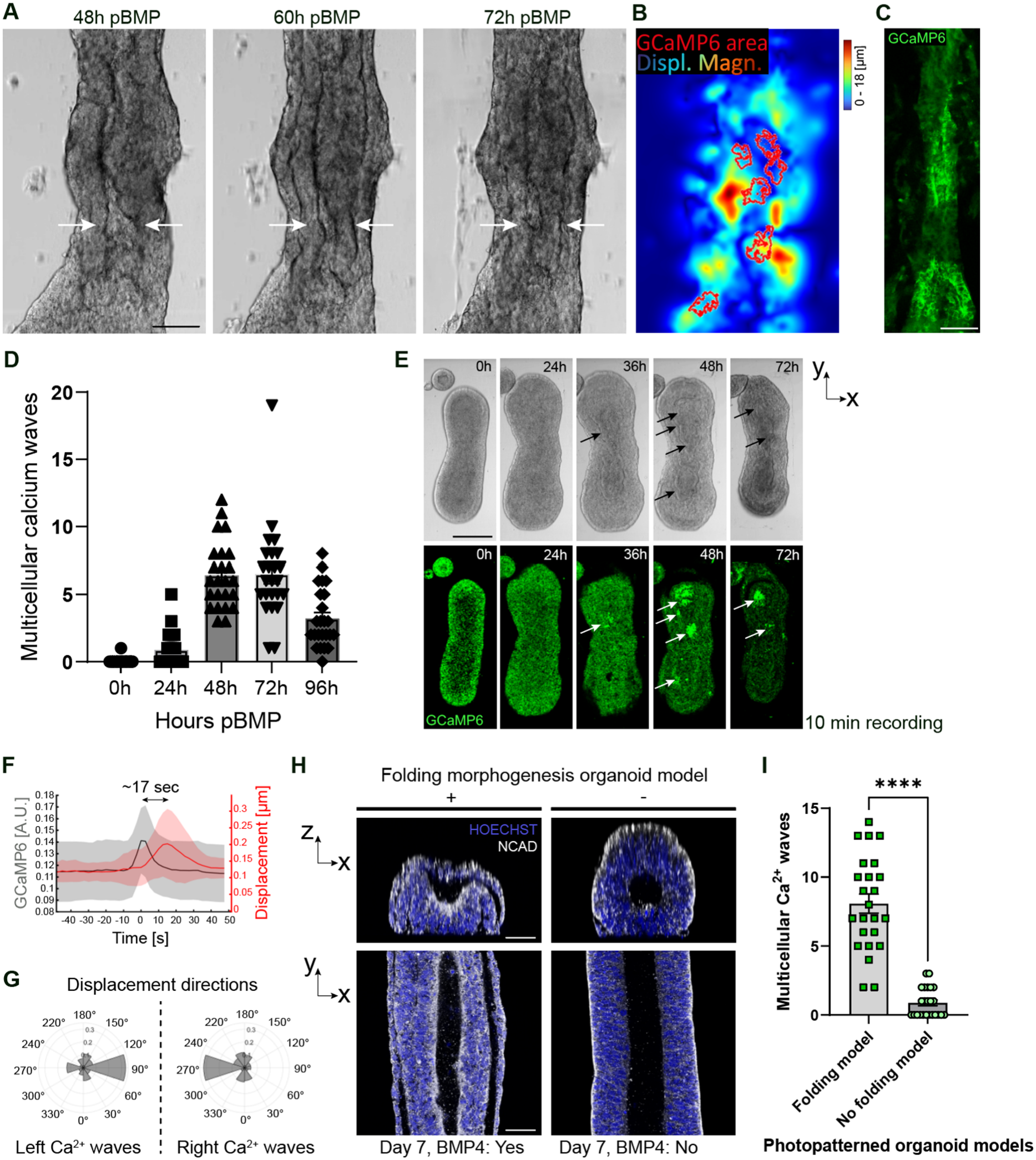
Multicellular calcium waves emerge during folding morphogenesis and precede directional local tissue movements driving in vitro neural tube closure. (**A**) Brightfield live imaging of a GCaMP6 neural tube organoid at 48, 60, and 72 h post-BMP4 showing progressive neural fold formation and convergence during in vitro neural tube closure (white arrows). (**B**) Representative displacement magnitude map overlaid with detected GCaMP6 wave areas (red contours) from the organoid in A, showing spatial coupling between calcium waves and local tissue deformation. (**C**) Representative GCaMP6 projection of a long organoid showing multicellular calcium wave activity during folding morphogenesis. (**D**) Quantification of detected multicellular calcium waves across developmental stages, showing peak calcium wave activity during folding morphogenesis. (**E**) Brightfield (top) and corresponding 10-minute GCaMP6 projection (bottom) during organoid development, showing emergence of folding morphogenesis together with multicellular calcium waves. Arrows indicate folding regions and associated calcium activity. (**F**) Temporal quantification of GCaMP6 intensity (black) and coupled local tissue displacement (red) showing calcium waves preceding associated local morphogenetic events. (**G**) Polar plots showing displacement vector orientation associated with calcium waves detected on the left or right side of the organoid, revealing directional tissue movements towards the organoid midline (dashed line) and neural tube closure. (**H**) Transverse (top) and longitudinal (bottom) sections comparing photopatterned organoid models with BMP4 (left, folding morphogenesis model) or without BMP4 (right, lumenized non-folding neural tube model), showing distinct tissue architectures. (**I**) Quantification of multicellular Ca²⁺ waves in folding (n = 24) and non-folding (n = 24) photopatterned organoid models, showing enrichment of spontaneous calcium waves specifically in the folding morphogenesis model. Each symbol represents one organoid. Data are mean ± s.e.m. from three independent biological replicates. Statistical significance was assessed using an unpaired two-tailed t-test. \*\*\*\**P* < 0.0001. Scale bars, 100 μm (**A**); 50 μm (**C**, **H**); 250 μm (**E**).

**Figure S3.**
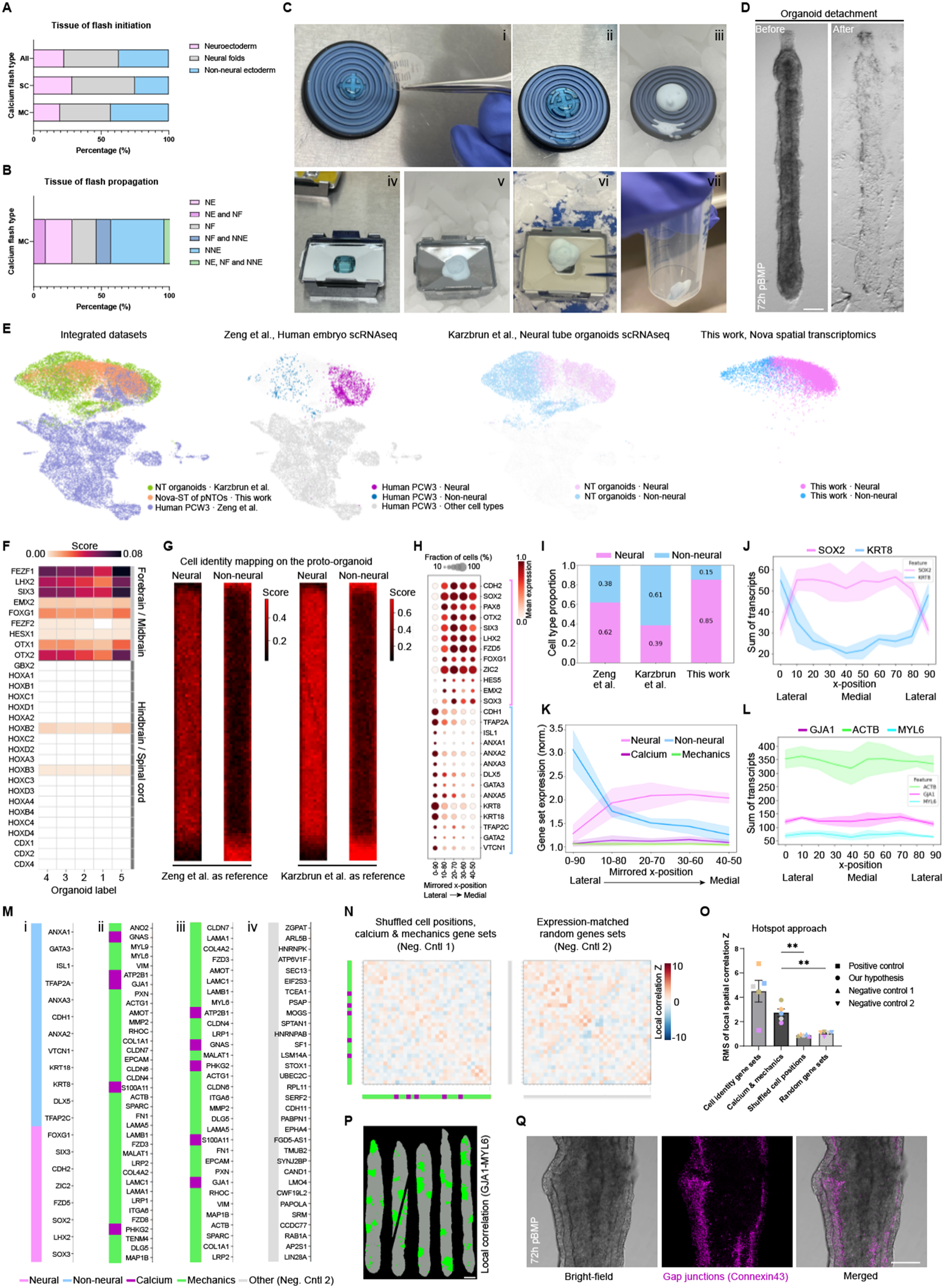
Spatial transcriptomics reveals organized cell identities and calcium-associated mechanical domains in folding neural tube organoids. (**A-B**) Quantification of the tissue domains for single-cell (SC) and multicellular (MC) calcium flash initiation (top) and propagation (bottom) between neuroectoderm (NE), neural folds (NF), and non-neural ectoderm (NNE). (**C**) Experimental workflow for photopatterned organoid isolation from the glass-bottom well (i) at 72 h post-BMP4, embedding (ii-iii), and orientation maintenance (iv-viii) before tissue sectioning and transfer onto the Nova spatial transcriptomics chip. (**D**) Brightfield images before and after organoid detachment from the culture well for spatial transcriptomics profiling. (**E**) Integration of this Nova spatial transcriptomics dataset with published human PCW3 embryo and neural tube organoid single-cell RNA-sequencing datasets. Left, integrated UMAP coloured by dataset origin. Centre and right, individual contributions from each reference dataset and this study, identifying neural (pink) and non-neural (blue) ectoderm populations, with other cell types shown in grey. (**F**) Regional identity scoring using forebrain/midbrain and hindbrain/spinal cord marker genes across organoids, showing predominant anterior neural identity. (**G**) Cell identity projection onto the proto-organoid map using independent published datasets as references, confirming that neural and non-neural spatial organization is conserved independently of the reference dataset used. (**H**) Dot plot showing the expression levels and fraction of cells expressing neural and non-neural identity markers across mirrored medio-lateral positions. (**I**) Relative proportions of neural and non-neural cell populations across datasets from Zeng et al., Karzbrun et al., and this study. Other cell types from Zeng et al. and neural crest cells from Karzbrun et al. were excluded from the quantification. (**J**) mRNA expression of representative neural (SOX2) and non-neural (KRT8) markers across the medio-lateral axis. (**K**) Spatial distribution of gene set scores across mirrored medio-lateral positions for neural, non-neural, calcium signalling, and mechanical programmes. (**L**) mRNA expression of representative calcium signalling and mechanical genes (GJA1, ACTB, and MYL6) across the medio-lateral axis. In panels J-L, the shading indicates s.e.m. and the centre line denotes the mean. (**M**) Gene sets comprising significantly correlated genes from neural, non-neural, calcium signalling and mechanical programmes used for Hotspot local correlation analysis in Figure 2H (i-ii) and Figure S3N (iii-iv), together with expression-matched negative control gene sets. (**N**) Hotspot local correlation matrices generated using shuffled cell positions (left) and expression-matched random gene sets (right), used as negative controls for Figure 2H. (**O**) Quantification of Hotspot local spatial correlations showing stronger coupling between calcium signalling and mechanical programmes compared with negative controls. Paired two-tailed t-test; \*\**P* < 0.01; matching colours indicate the same organoid. RMS, root mean square. (**P**) Local Pearson correlation map between GJA1 and MYL6 showing the top 10% most correlated spatial spots. (**Q**) Brightfield and live confocal imaging of Connexin-43 (GJA1) showing gap junction protein enrichment during folding morphogenesis in the same z-plane where calcium waves are recorded. Scale bars, 200 μm (**J**, **P**); 100 μm (**Q**).

**Figure S4.**
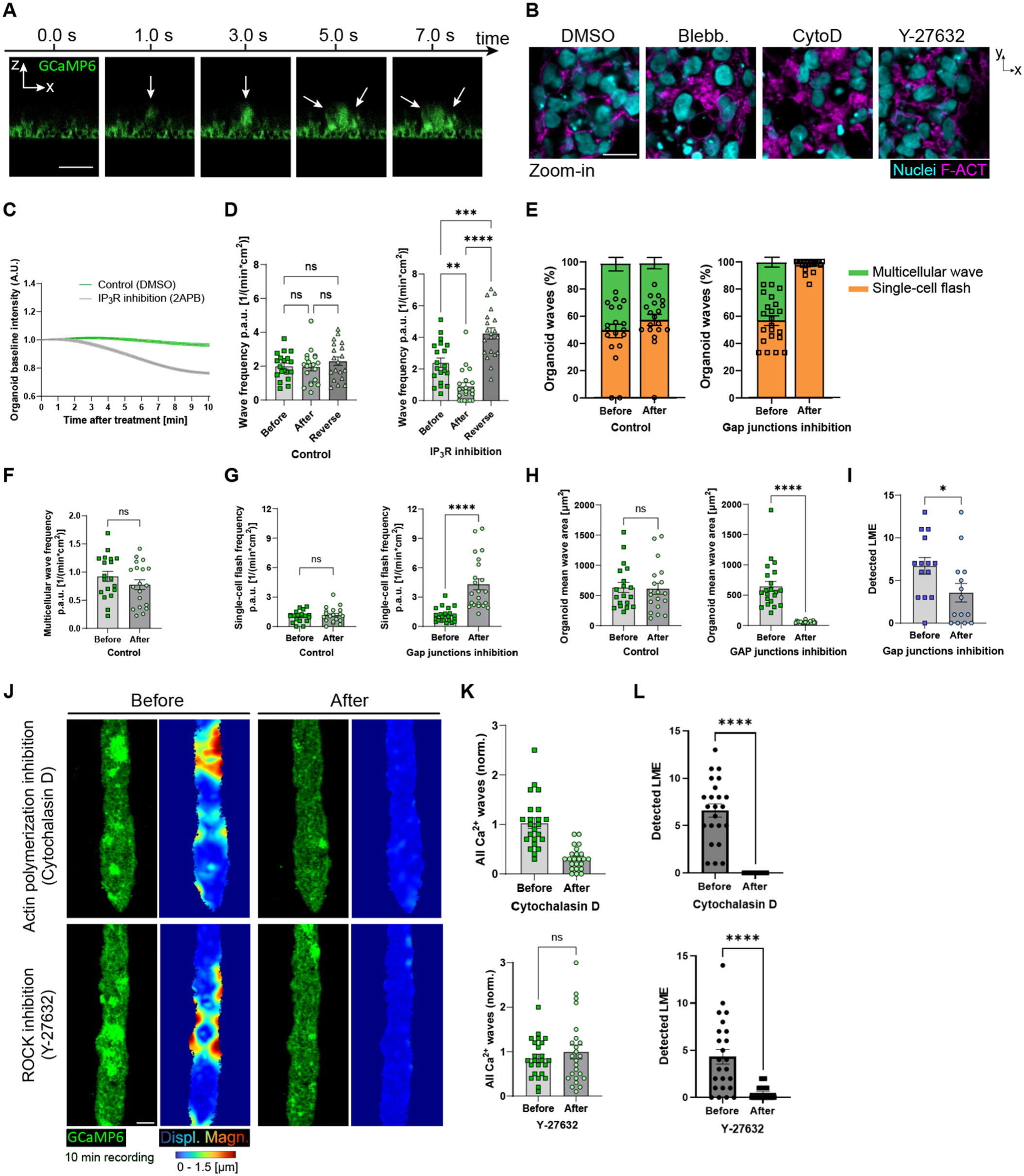
Perturbations establish calcium wave initiation and propagation as drivers of actomyosin-dependent local morphogenesis. (**A**) Representative side-view GCaMP6 time series showing initiation and propagation of a multicellular calcium wave across the neuroepithelium during folding morphogenesis. Arrows indicate sequential calcium wave propagation. (**B**) Higher-magnification views of control (DMSO) and mechanics-perturbed organoids treated with blebbistatin, cytochalasin D, or Y-27632 during folding morphogenesis, showing altered F-ACT organization (magenta) at 96 h post-BMP4. Images correspond to the higher-magnification longitudinal sections shown in the bottom panel of Figure 3C. (**C**) Quantification of normalized baseline GCaMP6 intensity over time in control (DMSO) organoids and after IP₃ receptor inhibition (2APB), immediately following treatment addition. (**D**) Quantification of total calcium flash frequency before treatment, after acute treatment, and after washout (reverse) in control (DMSO) organoids and after IP₃ receptor inhibition (2APB). (**E**) Quantification of organoid flashes classified as multicellular (MC) or single-cell (SC) before and after control (DMSO) treatment or gap junction inhibition (CBX), showing selective reduction of multicellular calcium waves. (**F**) Quantification of multicellular calcium flash frequency before and after control (DMSO) treatment. (**G**) Quantification of single-cell calcium flash frequency before and after control (DMSO) treatment or gap junction inhibition (CBX), showing increased single-cell calcium events following loss of intercellular propagation. (**H**) Quantification of mean calcium flash area in control (DMSO) organoids and after gap junction inhibition (CBX), showing reduced multicellular flash size after treatment. (**I**) Quantification of detected local morphogenetic events (LMEs) before and after gap junction inhibition (CBX). (**J**) Representative 10-minute GCaMP6 projections (left) and corresponding displacement magnitude maps (right) before and after actin polymerization inhibition (cytochalasin D, top) or ROCK inhibition (Y-27632, bottom). (**K**) Quantification of total calcium wave frequency before and after cytochalasin D (top) or Y-27632 (bottom) treatment. (**L**) Quantification of detected local morphogenetic events (LMEs) before and after cytochalasin D (top) or Y-27632 (bottom), showing loss of local tissue deformation following treatments despite persistent calcium activity. For all quantitative panels, each symbol represents one organoid. Data are from three independent biological replicates comprising n = 19 (DMSO), 20 (2APB), 22 (CBX), 26 (blebbistatin), 23 (cytochalasin D) and 24 (Y-27632) organoids. Statistical significance was assessed using two-way ANOVA followed by Tukey’s multiple-comparisons test (**D**) or paired t-tests (**E-I**, **K-L**). Data are mean ± s.e.m. \**P* < 0.05, \*\*\*\**P* < 0.0001. p.a.u., per area unit. Scale bars, 50 μm (**A**); 20 μm (**B**); 100 μm (**J**).

**Figure S5.**
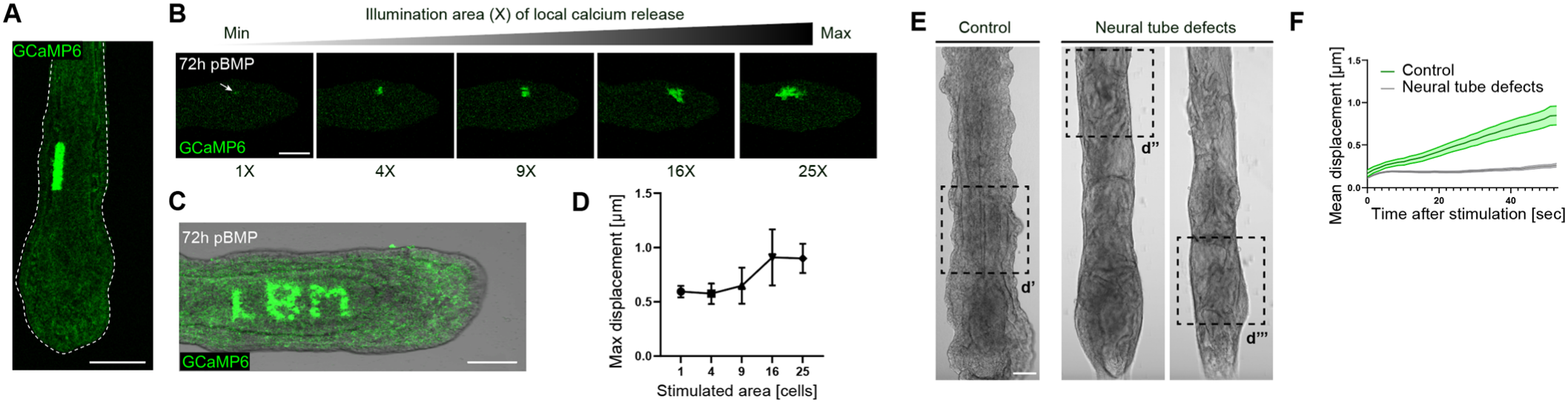
Bioengineered activation of calcium waves elicits tissue displacement and uncovers morphogenetic impairment in neural tube defect organoids. (**A**) Representative GCaMP6 imaging of the same organoid shown in Figure 4E following local Ca²⁺ uncaging with a larger stimulation area, showing spatially confined calcium activation. (**B**) Representative GCaMP6 imaging showing progressively increasing illumination areas (1x, 4x, 9x, 16x, and 25x) used for local Ca²⁺ uncaging during folding morphogenesis. (**C**) Representative brightfield image overlaid with GCaMP6 fluorescence following patterned local stimulation, showing spatially confined calcium activation. (**D**) Quantification of maximal tissue displacement as a function of stimulated area, showing increased displacement with larger local Ca²⁺ release. Data are mean ± s.e.m. from two independent biological replicates comprising n = 7 (1x), 8 (4x), 8 (9x), 7 (16x), 10 (25x) stimulations. (**E**) Full brightfield views of control and neural tube defect (NTD) organoids at the folding stage, with dashed boxes indicating the regions shown as higher-magnification images in Figure 4I. (**F**) Mean tissue displacement over time following local Ca²⁺ uncaging in control (n = 19) and NTD (n = 25) organoids, showing reduced morphogenetic responses in NTD organoids. The shading indicates s.e.m. and the centre line denotes the mean. Data are from three independent biological replicates. Scale bars, 100 μm (**A**-**C**, **E**).

**Figure S6.**
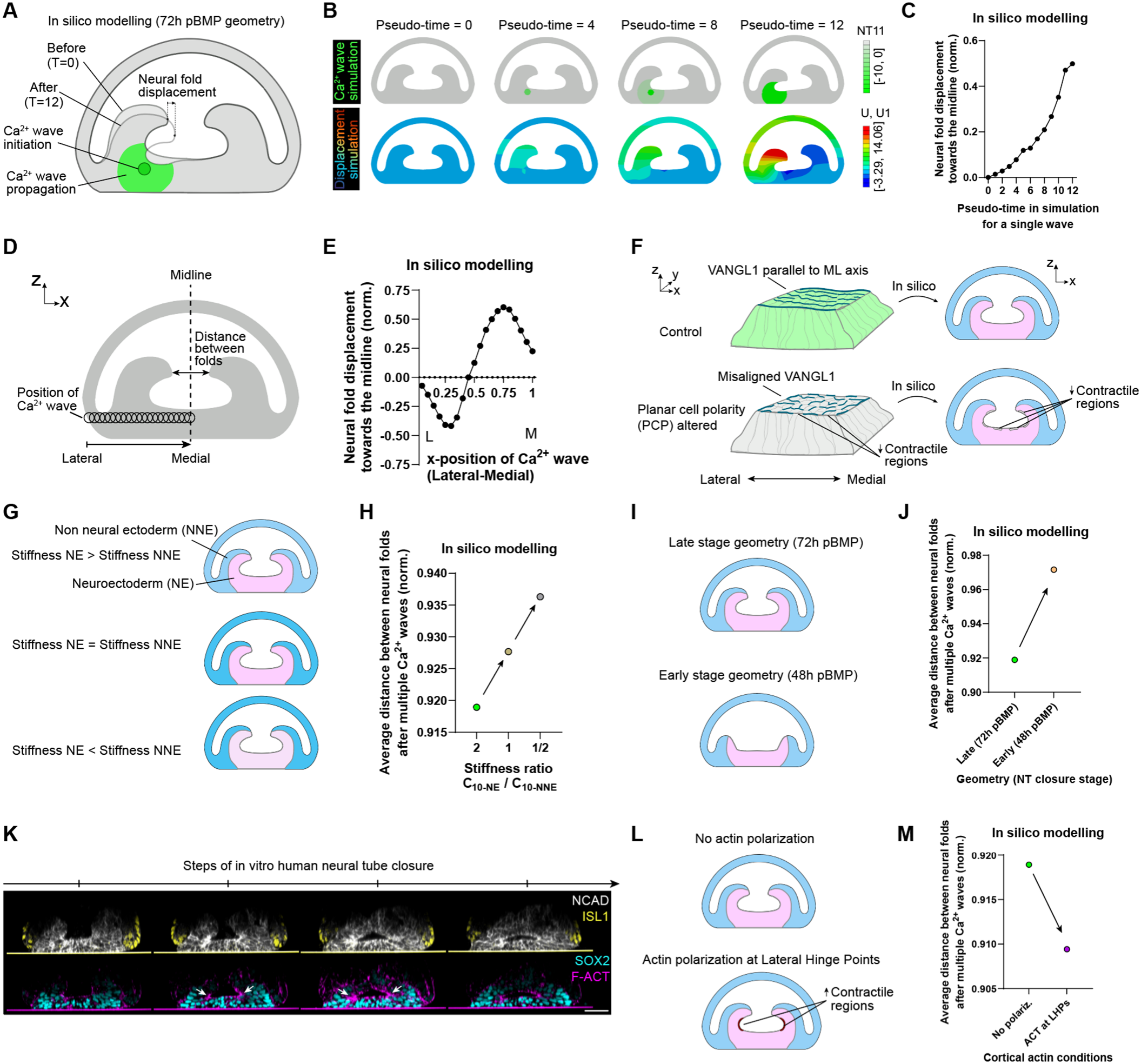
In silico modelling supports calcium wave-driven local morphogenesis and directional neural tube closure. (**A**) Schematic of the in silico model based on 72 h post-BMP4 organoid geometry, illustrating a single simulated calcium wave with local initiation and propagation, and the resulting local morphogenetic event driving neural fold displacement towards the midline over pseudo-time. (**B**) Representative simulation of a single calcium wave showing calcium wave initiation and progressive propagation (top) and the corresponding local tissue displacement (bottom) across successive pseudo-time points. (**C**) Quantification of neural fold displacement towards the midline over simulation time following a single calcium wave event. (**D**) Schematic illustrating the lateral-medial position of the calcium wave initiation and its effect on the distance between neural folds. (**E**) In silico quantification of neural fold displacement towards the midline as a function of calcium wave position along the lateral-medial axis, showing maximal displacement magnitude for movements directed towards neural tube closure. (**F**) Schematic of altered planar cell polarity (PCP) conditions, comparing control tissue organization with misaligned VANGL1 orientation and associated changes in contractile regions. Right, simulated conditions corresponding to the quantification shown in Figure 4L. (**G-H**) Model conditions testing different relative stiffness ratios between neuroectoderm (NE) and non-neural ectoderm (NNE) (**G**), and corresponding quantification of average neural fold distance after multiple calcium wave-associated local morphogenetic events (**H**). (**I-J**) Model conditions testing different organoid geometries representing late-stage (72 h post-BMP4) and early-stage (48 h post-BMP4) folding morphogenesis (**I**), and corresponding quantification of average neural fold distance after multiple calcium wave-associated local morphogenetic events (**J**). (**K**) Representative longitudinal sections showing progressive stages of in vitro human neural tube closure, highlighting neural (NCAD, SOX2) and non-neural (ISL1) markers, and F-ACT enrichment at lateral hinge points (white arrows) used to inform model assumptions. Scale bar, 50 μm. (**L-M**) Model conditions comparing the absence of cortical actin polarization with localized actin enrichment at lateral hinge points (LHPs) (**L**), and corresponding quantification of average neural fold distance after multiple calcium wave-associated local morphogenetic events (**M**).

**Figure S7.**
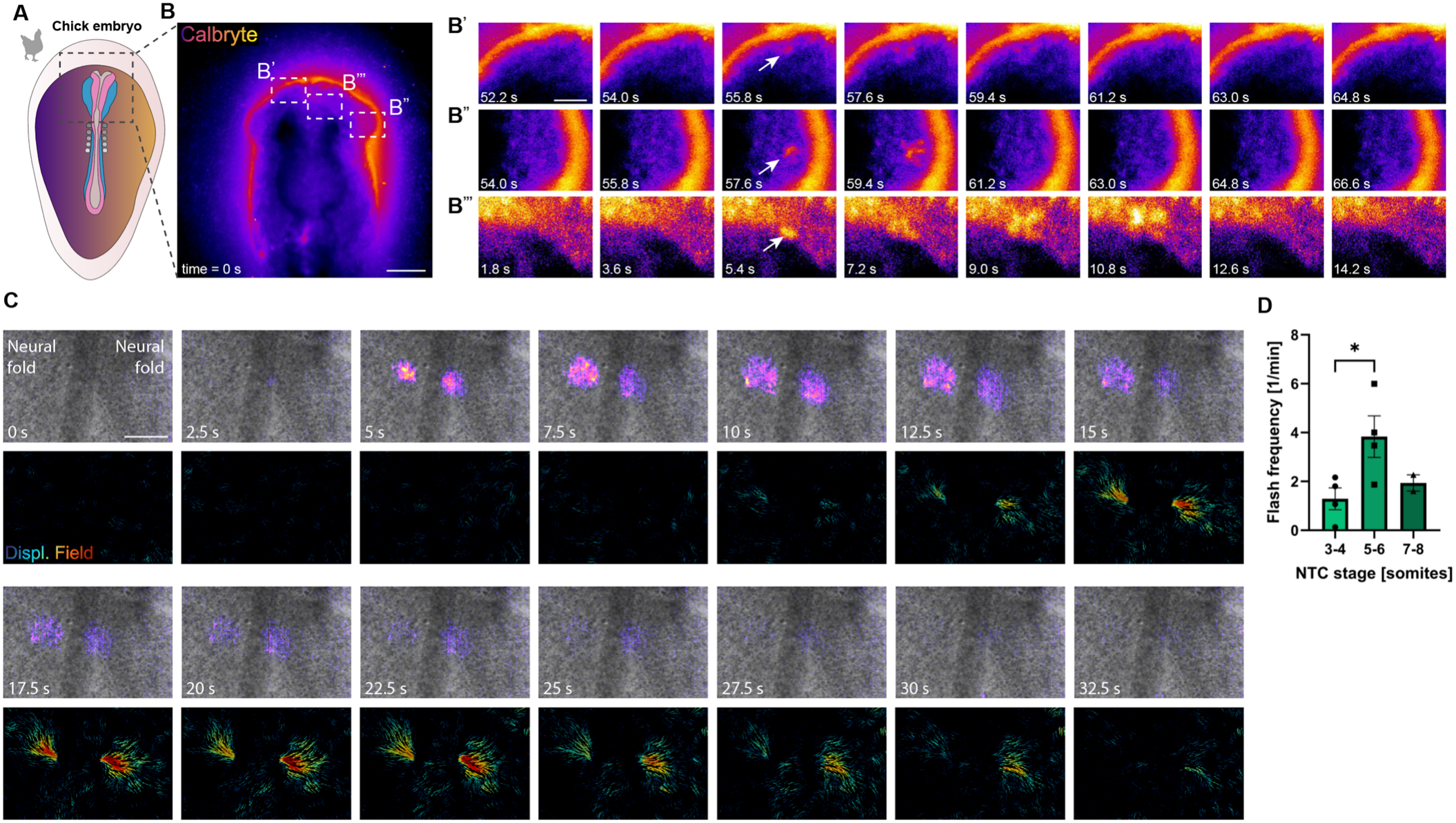
In vivo calcium wave dynamics and local displacements during chick neural tube closure. (**A**) Schematic of the chick embryo during neural tube morphogenesis showing the anterior region selected for live calcium imaging in panel B. (**B**) Representative Calbryte fluorescence image of the anterior neural tube region at the start of recording (time = 0 s), with dashed boxes indicating the regions shown at higher magnification in B′-B′′′. (**B′-B′′′**) Representative time series of calcium wave initiation and propagation at distinct regions of the anterior neural folds, showing spatially localized multicellular calcium activity. Arrows indicate calcium wave onsets. (**C**) Time-resolved imaging of two simultaneous calcium waves occurring at opposing neural folds (top) and the corresponding displacement field over time (bottom), showing local tissue movements directed towards neural tube closure following the calcium waves. (**D**) Quantification of calcium flash frequency across posterior neural tube closure (NTC) stages defined by somite number, showing peak multicellular calcium activity during intermediate closure stages. Data are mean ± s.e.m. from three independent biological replicates comprising n = 10 embryos. Statistical significance was assessed using an unpaired two-tailed t-test. \**P* < 0.05. Scale bars, 400 μm (**B**); 100 μm (**B’**, **C**).

## Supplementary Movies

### Movies S1 to S3

**Movie S1. Multicellular calcium waves precede local morphogenetic events during folding morphogenesis in human neural tube organoids.** Representative 10-minute high-temporal-resolution live imaging of a folding GCaMP6 human neural tube organoid showing spontaneous multicellular calcium waves (left), the corresponding displacement field (centre), and the associated kymograph (right). Calcium waves precede and spatially couple to local morphogenetic events, with tissue displacements directed towards the organoid midline.

**Movie S2. In vivo calcium wave dynamics during chick neural tube closure.** Representative high-temporal-resolution live imaging of a Calbryte-labelled chick embryo during neural tube closure showing spontaneous multicellular calcium waves recorded over 800 s. This recording corresponds to the embryo shown in Figure 5B.

**Movie S3. Calcium waves precede local morphogenetic events in vivo.** Representative 32.5-s high-temporal-resolution live imaging of a Calbryte-labelled chick embryo during neural tube closure showing two simultaneous multicellular calcium waves (top right), the corresponding brightfield imaging (top left), and the associated displacement field (bottom right). Calcium waves precede associated local tissue movements directed towards in vivo neural tube closure. This recording corresponds to the events shown in Figure 5C, D, G and Figure S7C.

## MATERIALS AND METHODS

### Human PSC lines and culture

Human pluripotent stem cells (hPSCs) used in this study included the GCaMP6f-WTC iPSC reporter line developed in Conklin lab^74^, the mono-allelic mEGFP-tagged TJP1 WTC iPSC line (ZO-1, Coriell Institute for Medical Research), the KOLF2-C1 iPSC line (WTSIi018-B-1), the mono-allelic mEGFP-tagged GJA1 WTC iPSC line (Connexin-43, Coriell Institute for Medical Research), the IPSC0028 iPSC line (Sigma-Aldrich), and a patient-derived hPSC line from a spina bifida patient carrying mutations in planar cell polarity pathway genes, as reported previously^57,70^. hPSCs were maintained on Matrigel-coated 6-well plates (Corning) in Essential 8 Flex medium (E8-Flex, Thermo Fisher Scientific) supplemented with 1% Penicillin-Streptomycin (Gibco) at 37°C and 5% CO₂, and passaged at 60-70% confluence. For passaging, colonies were treated with Dispase (Sigma-Aldrich) for 4 min at 37°C, followed by three PBS washes. Colonies were gently scraped and dissociated into small colony fragments by pipetting while avoiding complete single-cell dissociation. Cells were resuspended in 1 mL E8-Flex medium supplemented with 10 μM Y-27632 ROCK inhibitor (ROCKi, Hellobio), passaged at a 1:6 split ratio, and cultured in 2 mL E8-Flex medium containing ROCKi for 24 h. Medium was then replaced with 2 mL fresh ROCKi-free E8-Flex medium for an additional 48 h until cells reached the desired confluence.

### Photopatterned human neural tube organoids

Micropatterned adhesive substrates were generated using the PRIMO optical photopatterning system (Alvéole) on glass-bottom 12-well plates (Cellvis, D35-14) to geometrically confine human pluripotent stem cells (hPSCs). Glass-bottom wells were plasma-treated (0.278 torr, 6 min) and immediately coated with laminin (100 μg mL⁻¹ in PBS, 200 μL per well) for 30 min at room temperature to ensure stable hPSC attachment during subsequent culture. Wells were washed twice with HEPES buffer (0.1 M, pH 8.3-8.5, 150 μL per well) and incubated for an additional 30 min, followed by a final HEPES wash. PEG-SVA (100 mg mL⁻¹, Laysan Bio) was freshly prepared in cold HEPES buffer immediately before use. After removal of excess HEPES, 150 μL PEG-SVA solution was added to each well and incubated for 1 h at room temperature to passivate the glass surface. Wells were then washed three times with deionized water and air-dried. PLPP gel (Alvéole) was applied by mixing 1.54 μL PLPP with 60 μL filtered 100% ethanol directly in each well, followed by complete drying on a 70°C heating plate for approximately 2 h in the dark.

Micropatterns were generated using the PRIMO system with user-defined PNG designs, uploaded to Leonardo software (Alvéole) and projected using a 4X air objective. Standard configurations consisted of 16 long (2600 μm × 150 μm) and 10 short (1000 μm × 150 μm) rectangular photopatterns per well (Figure 1, B and C), although alternative geometries were also used (Figure S1, A to C). The defined geometry and stereotyped medio-lateral organization of these photopatterned organoids enabled reproducible spatial alignment of morphogenetic domains across independent samples for live imaging, spatial transcriptomics, and quantitative displacement analysis. After UV patterning, wells were washed three times with DMEM/F12 (Gibco) and incubated for 10 min before a final DMEM/F12 wash. Wells were then coated with 2 mL Matrigel solution (1% Matrigel in DMEM/F12), sealed, protected from light, and stored at 4°C overnight before cell seeding. Before use, wells were washed four times with DMEM/F12 to remove excess Matrigel. Before cell seeding, micropatterned wells were equilibrated in E8-Flex medium supplemented with 10 μM Y-27632 ROCK inhibitor (ROCKi). hPSCs at 70-80% confluence were washed three times with PBS and dissociated into single cells using TrypLE Express (Gibco) for 4 min at 37°C. Dissociation was stopped by transferring cells into pre-warmed DMEM/F12 containing 20% FBS. Cells were pelleted by centrifugation for 5 min, resuspended in E8-Flex medium supplemented with 10 μM ROCK inhibitor, and counted using a Neubauer chamber. For each D35-14 well, 9 × 10⁵ cells were seeded in 100 μL directly onto the central photopatterned glass area and incubated for 14 min at 37°C to promote attachment. E8-Flex medium containing ROCK inhibitor was then gently added from the side of the well, and weakly attached cells outside the patterned regions were removed by gentle pipetting. Cultures were maintained overnight in 2 mL E8-Flex medium containing ROCK inhibitor. Neural induction was subsequently performed as previously described^48^. Briefly, seeded micropatterns were washed to remove residual unattached cells and debris, and medium was replaced with N2 neural induction medium supplemented with 5 μM SB-431542 (TGF-β inhibitor, Stemgent) and 4% ice-cold Matrigel (hESCs qualified, Discovery Labware). Cultures were left undisturbed on the following day to allow epithelial lumen formation and three-dimensional tissue organization. On day 4, lumen formation was assessed by brightfield microscopy and medium was replaced with fresh N2 neural medium supplemented with 5 μM SB-431542 (N2SB). To induce neural fold formation and folding morphogenesis, cultures were subsequently exposed to N2SB medium supplemented with 5 ng mL⁻¹ BMP4 (Human recombinant, Preprotech). Medium was changed every 24 h, and neural tube organoids were analysed at the indicated time points after BMP4 addition. To generate lumenized non-folding neural tube organoids, the same differentiation protocol was used except that BMP4 was omitted from the culture medium (Figure 1K and Figure S2, H and I).

### Fast live organoid imaging

Live imaging experiments were performed using a Leica SP8 DIVE confocal microscope (Leica Microsystems) equipped with 10X or 20X air objectives and an environmental chamber maintained at 37°C and 5% CO₂. Time-lapse recordings were acquired over 10 min at 1.7 s intervals to resolve calcium wave initiation, propagation, and return to baseline. Unless otherwise indicated, images are shown as maximum projections of the complete 10 min recordings to visualize all independent calcium waves occurring during the acquisition period (Figure 1E, H, K; Figure 3, D to G; Figure 4B; Figure S2E). Simultaneous acquisition of the GCaMP6 fluorescence channel (488 nm excitation) and transmitted-light channel was performed to enable parallel quantification of calcium dynamics and tissue displacement (see subsequent Methods section). Confocal recordings were acquired ∼18 μm above the glass surface to capture calcium activity in both neural and non-neural ectoderm domains. For developmental time-course experiments, the same organoids were imaged for 10 min at successive developmental stages and returned to the incubator between imaging sessions (Figure 1E and Figure S2E).

### Image-based quantification of Ca²⁺ waves and local morphogenetic events

Calcium waves and local morphogenetic events (LMEs) were quantified using a free-form nonrigid image registration framework adapted from a previously developed Matlab-based pipeline originally designed for traction force microscopy applications^75,76^. Time-lapse brightfield images were used to quantify relative tissue displacements between consecutive time points. Because the short imaging interval produced highly similar consecutive frames, each image was registered to the frame acquired approximately 12 s earlier (7 time points) to improve detection of local displacement fields. B-spline-based image registration was performed using the open-source software Elastix^77,78^ across three scales with an image pyramid schedule, normalized cross-correlation as the similarity metric, and adaptive stochastic gradient descent as the optimizer. A total of 5,000 sample points per scale were used, and stopping criteria were set to maximum iteration numbers of 100, 200, and 200 for the three scales, respectively. This generated a time-resolved series of two-dimensional displacement vector fields, which were further processed in Matlab for LME detection. To define the organoid region, a time projection of the GCaMP6 channel was used to generate a high-contrast image that was binarized using Otsu thresholding followed by hole filling and area opening to remove small objects (<500 pixels). This mask was used both to define the organoid central axis and to exclude displacement vectors originating outside the tissue. Regions with displacement magnitude greater than 0.4 μm were identified and assembled into a pseudo-three-dimensional binary matrix in which the z-axis represented time. To exclude transient noise, regions persisting for fewer than approximately 16 s (9 time points) were removed. The remaining regions were defined as LMEs, from which event number, spatiotemporal size, location, mean displacement magnitude, and displacement vector orientation were quantified. Ca²⁺ waves were detected from GCaMP6 time-lapse recordings using a similar pseudo-three-dimensional masking approach. Pixels with fluorescence intensity above the 99.5th percentile across the full time-lapse were selected, followed by hole filling and area opening to remove small spurious objects (<100 pixels). The resulting connected regions were defined as Ca²⁺ waves, from which event number, spatiotemporal size, initiation site, and propagation direction were quantified. Each detected LME was linked to its nearest Ca²⁺ wave by identifying the closest spatiotemporal starting position using the Matlab function knnsearch, while preserving event timestamps for temporal correlation analysis. Kymographs were generated by collapsing the y-axis of the pseudo-three-dimensional Ca²⁺ wave masks and enhancing contrast in the corresponding displacement magnitude maps. Ca²⁺ uncaging datasets were analysed using the same framework by quantifying mean tissue displacement within 100 × 200 μm windows centred on the UV illumination coordinates recorded during microscopy acquisition. Displacements were calculated by registering time-lapse images acquired before and after local UV stimulation. Equivalent procedures were applied to in vivo chick embryo recordings. To maintain comparable detection sensitivity, the displacement threshold used for LME detection was increased to 0.7 μm because the physical pixel size was approximately twofold larger than in the in vitro recordings. Image registration was performed using a temporal step of 4 frames to preserve an approximately 14 s interval comparable to the in vitro analysis.

### Whole-mount immunostaining and imaging

Neural tube organoids were fixed in 4% paraformaldehyde (PFA; Santa Cruz Biotechnology, 30525-89-4) for 1 h at room temperature followed by three PBS washes. Organoids were then incubated overnight at 4°C in permeabilization and blocking solution containing 0.3% Triton X-100 (PanReac AppliChem ITW Reagents, 9002-93-1) and 0.5% bovine serum albumin (BSA; Sigma-Aldrich, A7906-100G) in PBS. Primary antibodies diluted in permeabilization and blocking solution were incubated with organoids for 48 h at 4°C. Samples were subsequently washed three times in PBS and incubated overnight in PBS at 4°C. Secondary antibodies, Hoechst, and/or phalloidin diluted in permeabilization and blocking solution were incubated with organoids for 24 h at 4°C prior to PBS washing and imaging. Primary antibodies included: SOX2 (goat, R&D Systems, AF2018-SP, 1:200), NCAD (rabbit, Abcam, ab18203, 1:200), ECAD (mouse, Abcam, ab76055, 1:200), PAX6 (rabbit, BioLegend, 901301, 1:200), ISL1 (mouse, DSHB, 39.4D5, 1:200), TFAP2α (rabbit, Abcam, ab108311, 1:200), Fibronectin (mouse, Abcam, ab6328, 1:200), OTX2 (rabbit, Abcam, ab21990, 1:200), and PAX3 (mouse, R&D Systems, MAB2457, 1:200). Secondary antibodies and dyes included: Alexa Fluor 488 donkey anti-goat (Invitrogen, 1:500), Alexa Fluor 555 donkey anti-mouse (Invitrogen, A-31570, 1:500), Alexa Fluor 594 donkey anti-mouse (Invitrogen, 1:500), Alexa Fluor 647 donkey anti-rabbit (Invitrogen, A-32795, 1:500), Phalloidin-iFluor 488 (Abcam, ab176753, 1:3000), Alexa Fluor 647-conjugated phalloidin (Abcam, 1:500), and Hoechst 33258 (Millipore Sigma, 94403, 1:2000). Fixed samples were imaged using a Leica SP8 TCS confocal microscope (Leica Microsystems). Live imaging of ZO-1 organoids was performed using a Nikon Ti2 Eclipse inverted microscope (Nikon) equipped with environmental incubation. For dextran exclusion assays, GCaMP6-expressing organoids were incubated with Texas Red-dextran (40 kDa; Thermo Fisher Scientific) for 40 min before imaging using a Leica SP8 DIVE confocal microscope (Leica Microsystems).

### Photopatterned organoid preparation for spatial transcriptomics

Photopatterned neural tube organoids were generated using the KOLF2-C1 iPSC line (WTSIi018-B-1). At 72 h post-BMP4, the organoids were collected for spatial transcriptomics under RNase-free conditions. All materials and work surfaces were decontaminated with 70% ethanol and RNaseZap (Sigma-Aldrich, R2020). Culture medium was removed, and organoids were detached from glass-bottom dishes (IBL Baustoff+Labor) by cutting the glass compartment with a diamond pencil (Usbeck Laborgeräte KG). Cold OCT compound (Immunologic) was added immediately, and samples were frozen on dry ice. Frozen organoids were separated from the glass substrate using a sterile blade (Fisher Scientific) while maintained on dry ice. Samples were then transferred to metallic molds (Leica Biosystems), oriented horizontally, embedded in OCT, and stored at −80 °C until cryosectioning.

### Cryosectioning and Nova-ST chip processing

Fresh-frozen OCT-embedded organoids were cryosectioned at 10 µm thickness using a Thermo Scientific CryoStar NX70 cryostat under RNase-free conditions. Blocks were trimmed to the uppermost tissue layer, and serial sections were collected at 10 µm intervals until the desired depth near the basal region of the organoid was reached. Sections were mounted onto Nova-ST chips for downstream spatial transcriptomic analysis. Nova-ST processing was performed as previously described^79^. Briefly, tissue sections underwent H&E staining followed by brightfield imaging. Samples were permeabilized with pepsin to release RNA, and first-strand cDNA synthesis was performed overnight directly on the chip surface. Excess capture probes were removed by exonuclease treatment, followed by enzymatic tissue clearing. Captured transcripts then underwent second-strand synthesis to generate double-stranded cDNA, which was extracted, purified using Ampure XP beads, and amplified by random primer extension PCR. Indexing PCR was subsequently performed to generate sequencing-ready libraries, which were quality-controlled, normalized, and sequenced on an Illumina NextSeq 2000 platform.

### Spatial transcriptomics data analysis

#### Data processing

Nova-ST spatial transcriptomic data were processed in Scanpy at 10 µm bin resolution. Regions of interest (ROIs) were manually defined in Fiji using H&E-stained images aligned to spatial coordinates and converted to Shapely polygons. Spots located outside annotated ROIs were excluded. Five organoids were retained for downstream analysis. Quality control was performed independently for each slide on raw count matrices. Spots with fewer than 10 or greater than or equal to 12,500 detected genes, more than 15% mitochondrial reads, or greater than or equal to 100,000 total counts were excluded. Genes detected in fewer than 10 spots were removed. Filtered slides were subsequently merged into a single AnnData object. To enable cross-organoid comparison, spatial coordinates were aligned by rotating each organoid independently using manually defined angles to normalize orientation across slides.

#### Normalized spatial grid

To account for variation in organoid size and geometry, each organoid was independently discretized into a normalized 100 × 10 spatial grid comprising 100 anterior-posterior bins (1% intervals) and 10 medio-lateral bins (10% intervals). Binning was based on percentile intervals of each organoid’s own coordinates rather than absolute distances. Assuming medio-lateral symmetry, the 10 medio-lateral bins were folded into 5 by summing mirrored pairs (0-10% with 90-100%, 10-20% with 80-90%, 30-40% with 70-80%, 50-60% with 60-70%), generating a symmetric representation for downstream spatial analyses.

#### Joint reference atlases and spatial mapping

Two single-cell RNA-sequencing reference datasets were used for spatial mapping: human neural tube organoids at 72 h post-BMP4^48^, and post-conceptional week 3 human embryo cells^66^. Both references were matched to our cultured organoid dataset and preprocessed as described in the original studies. Leiden clusters were independently annotated in each dataset as neural, non-neural, or neural crest based on curated marker-gene expression and cluster-specific marker rankings. For joint integration, both references and the spatial query were re-filtered using uniform quality-control thresholds (≥2 and <12,500 detected genes, <15% mitochondrial reads, <100,000 total counts; genes detected in ≥3 cells). Reference datasets were inner-joined on shared genes and concatenated using dataset identity as the batch variable. The 3,000 most highly variable genes were selected from the counts layer using batch-aware Seurat v3 selection. Counts were normalized to 10,000 per cell, log-transformed, scaled to unit variance with clipping at 10, and reduced by principal component analysis (50 PCs). Batch correction was performed using Harmony (theta = 5), followed by neighbourhood graph construction (15 neighbours, 30 PCs) and UMAP embedding. Spatial spots were projected into the integrated reference space using 15-nearest-neighbour mapping in shared gene space as previously described^80^. Query and reference datasets were restricted to shared genes with identical normalization. For each spatial spot, the 15 nearest reference cells were identified using cosine distance, and projected UMAP and Harmony-PCA coordinates were calculated as the inverse-distance-weighted mean of neighbouring reference cells.

#### Cell2location deconvolution

Per-spot cell-type abundances were estimated using cell2location, performed independently for each reference atlas^48,66^ using manual annotations as signature sources. Genes were filtered using recommended thresholds (cell_count_cutoff = 5, cell_percentage_cutoff2 = 0.03, nonz_mean_cutoff = 1.12). The reference regression model was trained for 1,000 epochs on raw counts, and the spatial deconvolution model for 20,000 epochs (N_cells_per_location = 2, detection_alpha = 20; all other parameters default). Posterior 5th-percentile estimates (q05) of neural and non-neural abundances were used for downstream analysis. For visualizations requiring a single label per spot, each spot was assigned a binary neural or non-neural identity according to the higher q05 abundance. Unless otherwise stated, the Karzbrun-reference deconvolution was used. Neural crest-labelled spots were excluded from composition analyses.

#### Spatial co-expression and spatial autocorrelation analysis

Per-dataset proportions of neural and non-neural cells or spots were calculated using manual annotations for scRNA-seq references and binary identities from the Karzbrun-reference cell2location run for the spatial query and visualized as stacked bars (Figure S3I). To identify local pairwise co-expression hotspots (Figure 2G and Figure S3P), per-spot Pearson correlations were calculated for selected gene pairs within a spatial neighbourhood of k = 196 nearest neighbours. Correlation maps were thresholded at the 90th percentile of valid values to define co-expression hotspots corresponding to the top 10% of spots. Spatial autocorrelation analysis was performed using Hotspot on raw counts with the UMI-adjusted negative binomial (DANB) model and an unweighted k = 196 nearest-neighbour graph. Per-gene autocorrelation Z-scores and false discovery rates were calculated, and genes with FDR < 0.05 were retained. Pairwise local correlations were then computed for genes involved in cell identity, calcium signalling, and mechanotransduction and visualized as clustered heatmaps (Figure 2H). Specificity of spatial autocorrelation was assessed using two null models. First, spatial coordinates were randomly permuted before neighbourhood graph construction, disrupting spatial structure while preserving expression and library-size distributions (Figure S3N). Second, expression-matched random gene sets were generated for each calcium/ mechanotransduction gene using binned matching of mean expression levels, and Hotspot Z-scores were recalculated to test whether observed calcium-mechanical autocorrelation exceeded that of comparably expressed but functionally unrelated genes (Figure S3, N and O).

#### Live imaging of gap junctions

To visualize gap junction formation and spatial localization during neural tube morphogenesis, organoids were generated using a monoallelic mEGFP-tagged GJA1 WTC iPSC line expressing endogenous Connexin-43 (Coriell Institute for Medical Research). Live confocal z-stacks were acquired from the same organoids at distinct stages of neural tube development, including 0 h, 24 h, 48 h, and 72 h post-BMP4 induction. All z-stack acquisitions were performed using identical imaging parameters across developmental stages, including a constant number of optical sections and a z-step size of 2.41 μm. For visualization of Connexin-43 distribution, maximum z-projections of the fluorescent channel were generated (Figure 2I). In addition, brightfield and fluorescent images were acquired at approximately 18 μm above the glass surface, corresponding to the imaging plane used for calcium wave recordings in GCaMP6-expressing organoids (Figure S3Q).

#### Pharmacological treatments

For acute pharmacological perturbation experiments, GCaMP6-expressing neural tube organoids were live imaged using a Leica SP8 DIVE confocal microscope (Leica Microsystems) equipped with a 10X air objective. Simultaneous acquisition of the GCaMP6 fluorescence channel (488-nm laser excitation) and transmitted-light channel was performed to enable parallel quantification of calcium dynamics and tissue displacements. Fast time-lapse imaging was acquired over 10 min with an imaging interval of approximately 1.7 s at ∼18 μm above the glass surface. Acute pharmacological perturbations were performed during the folding morphogenesis stage between 48 h and 72 h post-BMP4 induction. Organoids were imaged before treatment and subsequently re-imaged following acute pharmacological exposure, enabling quantification of calcium dynamics and tissue deformation within the same morphogenetic structure while minimizing variability between independent organoids. For each acquisition, two organoids were imaged simultaneously. Each biological replicate consisted of four sequential acquisitions (eight organoids total), and experiments were performed across three independent biological replicates (24 organoids per treatment condition). Acute treatment imaging was performed between 10 min (beginning of the first acquisition) and 50 min (end of the final acquisition) after compound addition. Recordings acquired during the first 10 min immediately following compound addition were used exclusively for Figure S4C. Pharmacological perturbations were performed using 50 μM 2APB (IP3R inhibitor, Sigma-Aldrich), 100 μM carbenoxolone (CBX, gap junction inhibitor, Sigma-Aldrich), 25 μM blebbistatin (Blebb, Myosin II inhibitor, Sigma-Aldrich), 1 μM cytochalasin D (CytoD, actin polymerization inhibitor, Tocris), 20 μM Y-27632 (ROCK inhibitor, Hellobio), or 10 μM GsMTx4 (mechanosensitive ion channel inhibitor, Hellobio). Control conditions consisted of an equivalent volume of DMSO matching the highest concentration used across pharmacological treatments. For washout experiments, culture medium was replaced with freshly prepared neural induction medium supplemented with SB and BMP4. For long-term mechanics inhibition experiments, organoids were continuously exposed to pharmacological inhibitors or DMSO for 36 h, from the folding morphogenesis stage (60 h post-BMP4) until the neural tube closure stage (96 h post-BMP4). Statistical analysis and graph generation were performed with GraphPad Prism.

#### Calcium uncaging and neural tube defect organoids

GCaMP6-expressing neural tube organoids at 72 h post-BMP4 were imaged by fast live confocal microscopy for 10 min at 1.7 s intervals before and after addition of the calcium cages (5 μM DMNPE-4 AM caged calcium, Tocris, resuspended in N2SB medium supplemented with 5 ng mL⁻¹ BMP4) (Figure 4, A and B). The post-treatment condition was recorded approximately 40 min after calcium cage addition. Local calcium uncaging was subsequently performed using the photobleaching module of LASX software (Leica Microsystems). Individual stimulation points were exposed for 100 ms, with neighbouring stimulation sites spaced ∼20 μm apart. Uncaging was performed either using defined spatial patterns (“KUL” in Figure 4G and “LBM” in Figure S5B) or using increasing numbers of stimulation points (1, 4, 9, 16, or 25 points, Figure S5, B to D). Neural tube defect organoids were generated from patient-derived spina bifida iPSCs carrying mutations in the planar cell polarity pathway genes VANGL1, CELSR1, and SEC24B. Patient-derived organoids were seeded onto photopatterned substrates and cultured in parallel with control GCaMP6 iPSCs-derived organoids and IPSC0028-derived organoids under identical differentiation conditions. At 72 h post-BMP4, organoids were imaged in brightfield before addition of calcium cages. Prior to local uncaging stimulation, a reference image was acquired for subsequent displacement quantification. Local calcium activation was then induced using 20 stimulation points in both control and neural tube defect organoids. Statistical analysis and graph generation were performed with GraphPad Prism.

#### In silico modelling

To investigate how isotropic local calcium waves-associated morphogenetic events mechanically contribute to large-scale neural tube morphogenesis, we developed a finite-element model in Abaqus 2023 based on a two-dimensional cross-sectional (XZ) representation of an inner neuroectoderm (NE) and an outer non-neural ectoderm (NNE). The simulation captures how isotropic and spatially-localized deformations induce epithelial bending and directional fold convergence without explicitly modelling biochemical dynamics. Organoid geometries were reconstructed from experimentally derived morphologies at early (48 h post-BMP4) and late (72 h post-BMP4) stages and represented using three-node linear plane-stress elements (Abaqus element type CPS3 with a sweeping seed size of 2 μm). The geometrical representations were partitioned into two distinct tissue layers corresponding to the NE and NNE regions. Both NE and NNE were modelled as incompressible Neo-Hookean hyperelastic materials (C_10_-_NE_ = 500 Pa and C_10_-_NNE_ = 250 Pa). The basal boundary was fixed to replicate substrate attachment. Ca²⁺ wave-induced local events were implemented as spatially localized quasi-static deformations using a two-step incremental thermal expansion analogy (Abaqus step Static, General). The first step, the event initiation, was defined as the active deformation of a circular region (20 μm diameter) that expanded concentrically into an annulus (80 μm outer diameter) during propagation, being step two. Ca²⁺-dependent local deformations were simulated by prescribing regional temperature decreases, with thermal expansion coefficients defining local deformation. An higher effective deformation (thermal expansion coefficient α = 0.020 K^-1^) was assigned to regions with Ca²⁺ activation. To quantify positional effects, 20 initiation sites were always sampled along the lateral-to-medial axis (x=0 lateral edge; x=1 midline). To approximate misaligned medio-lateral VANGL1 polarity, PCP-defective domains were modelled as heterogeneous apical regions with reduced deformation (α = 0.005 K^-1^) in the XZ plane. The effect of NE and NNE stiffnesses on folding was evaluated by varying the relative stiffness ratios between the two tissues (C_10-NE_/C_10-NNE_=0.5-2). To simulate actin-enriched hinge regions, lateral domains were implemented with increased apical deformation (α = 0.040 K^-1^). Neural fold displacement was quantified as the medio-lateral displacement of fold boundary nodes normalized to the initial fold-to-midline distance. Closure efficiency was defined as the normalized distance between opposing folds and averaged across all medio-lateral initiation positions.

### Chick embryo culture and in vivo fast live imaging

#### Rhombocervical and posterior neural tube morphogenesis

Fertile Livorno white eggs of species *Gallus gallus* (Avicoli Ornamentali, Forlì, Italy) were incubated at 37°C for 34 h to reach Hamburger and Hamilton (HH) stage 8. Embryos were dissected and put in Early Chick (EC) culture following a published protocol^81^. Excess yolk was washed off using Pannett-Compton saline and embryos with rhombocervical neuropores were selected. The vitelline membrane was windowed using a tungsten needle to expose the neuropore. For calcium imaging, Calbryte 590 (AAT Bioquest) was reconstituted with DMSO at a stock concentration of 1 mM. The embryos were incubated with 10 µM of this stock in PBS for 1h at 37°C. After a quick rinse with PBS, the embryos were then incubated for 30 min at 37°C. In experiments where membrane signal was needed, the embryos were then stained with 1:100 CellMask green plasma membrane (C37608, Invitrogen) in PBS for 20 min at 37 °C. Excess CellMask was washed off with PBS and the embryos were moved to a preheated microscope stage. Live imaging was performed on a Leica CTR600 equipped with NL5 scanning confocal system with a time step of 2.5 sec at 10X magnification. Scanning speed was 1 frame per second for both brightfield and fluorescence, and laser powers used were 75% for 488 (CellMask) and 100% for 561 (for Calbryte).

Anterior neural tube morphogenesis. Fertilized chicken eggs were incubated between 28 and 40 hours of development, corresponding to stages spanning anterior neural tube morphogenesis. Embryos were loaded with 10 µM Calbryte™ 520 AM (Ozyme, ATB20650), prepared according to the manufacturer’s instructions, by depositing the dye solution beneath the vitelline membrane using mouth pipetting in ovo. After a 30-minute incubation in ovo, embryos were briefly rinsed with warm HBSS and imaged directly in the egg using a Leica Thunder Model Organism Macroscope equipped with LED illumination and 1X air objective. Time-lapse imaging was performed using the GFP filter set to detect Calbryte fluorescence. Movies were acquired continuously for 15 minutes with an exposure time of 300 ms per frame, using acquisition settings optimized to minimize phototoxicity while preserving signal intensity.

## ACKNOWLEDGEMENTS

We thank the members of the Ranga lab for critical reading of the manuscript, Bart Smeets and Luc Leybaert for discussion on multicellular calcium waves, Paula Longas for help on sample preparation for spatial transcriptomics, Dries Janssen and Federico Cantoni for providing samples for spatial transcriptomics protocol development, Andrea Maset and Ioakeim Ampartzidis for help with the Calbryte assays in chick embryos. We apologize to colleagues whose work could not be cited owing to space limitations.

## AUTHORS CONTRIBUTIONS

L.M. designed, conducted and analyzed all in-vitro experiments and designed and analyzed all in-vivo experiments. J.B-F. with L.M. designed and implemented the automated image analysis pipeline. M.V. helped in conducting and analyzing in-vitro experiments. S.G., N.E. and A.R.A.F. provided guidance during experimental design. S.L. and K.D., together with L.M., and supervised by S.A. and A.R. conducted spatial transcriptomic analysis, with sample preparation conducted by E.R.B., L.M., M.W. and S.P.. X.J. with L.M., supervised by B.G., conducted and interpreted finite element computational analysis. F.S. performed sequencing and verification of the NTD cell line. J.V.L. with L.M., supervised by J.L., conducted initial photopatterning experiments. E.M. and C.G. designed, conducted and interpreted in-vivo chick embryo experiments. A.R. conceived the study, designed experiments and interpreted data. L.M. and A.R. wrote the manuscript. All authors reviewed and approved the manuscript.

## DATA AVAILABILITY

All raw sequencing data, and the combined processed and metadata files generated in this study are available at GEO (GSE335313 - Reviewer Token: uhazqsmibhybtwx).

## CODE AVAILABILITY

MATLAB code for calcium waves and local morphogenesis quantification is available on GitHub at https://github.com/JorgeBarrasaFano/LMEdetection.

## DECLARATION OF GENRATIVE AI AND AI-SSISTED TECHNOLOGIES IN THE MANUSCRIPT PREPARATION PROCESS

During the preparation of this work, the authors used Claude Sonnet 5.5 for suggesting edits to the text. The authors reviewed and edited the output as needed and take full responsibility for the content of the published article.

## References

1. Heisenberg, C.-P., and Bellaïche, Y. (2013). Forces in tissue morphogenesis and patterning. Cell 153, 948–962. 10.1016/j.cell.2013.05.008.

2. Collinet, C., and Lecuit, T. (2021). Programmed and self-organized flow of information during morphogenesis. Nat. Rev. Mol. Cell Biol. 22, 245–265. 10.1038/s41580-020-00318-6.

3. Martin, A.C., Kaschube, M., and Wieschaus, E.F. (2009). Pulsed contractions of an actin-myosin network drive apical constriction. Nature 457, 495–499. 10.1038/nature07522.

4. Solon, J., Kaya-Çopur, A., Colombelli, J., and Brunner, D. (2009). Pulsed forces timed by a ratchet-like mechanism drive directed tissue movement during dorsal closure. Cell 137, 1331–1342. 10.1016/j.cell.2009.03.050.

5. Rauzi, M., Lenne, P.-F., and Lecuit, T. (2010). Planar polarized actomyosin contractile flows control epithelial junction remodelling. Nature 468, 1110–1114. 10.1038/nature09566.

6. Kim, H.Y., and Davidson, L.A. (2011). Punctuated actin contractions during convergent extension and their permissive regulation by the non-canonical Wnt-signaling pathway. J. Cell Sci. 124, 635–646. 10.1242/jcs.067579.

7. Lindner, B., García-Ojalvo, J., Neiman, A., and Schimansky-Geier, L. (2004). Effects of noise in excitable systems. Phys. Rep. 392, 321–424. 10.1016/j.physrep.2003.10.015.

8. Gelens, L., Anderson, G.A., and Ferrell, J.E., Jr. (2014). Spatial trigger waves: positive feedback gets you a long way. Mol. Biol. Cell 25, 3486–3493. 10.1091/mbc.E14-08-1306.

9. Deneke, V.E., and Di Talia, S. (2018). Chemical waves in cell and developmental biology. J. Cell Biol. 217, 1193–1204. 10.1083/jcb.201701158.

10. Di Talia, S., and Vergassola, M. (2022). Waves in embryonic development. Annu. Rev. Biophys. 51, 327–353. 10.1146/annurev-biophys-111521-102500.

11. Whitaker, M. (2006). Calcium at fertilization and in early development. Physiol. Rev. 86, 25–88. 10.1152/physrev.00023.2005.

12. Chang, J.B., and Ferrell, J.E., Jr. (2013). Mitotic trigger waves and the spatial coordination of the Xenopus cell cycle. Nature 500, 603–607. 10.1038/nature12321.

13. Bement, W.M., Leda, M., Moe, A.M., Kita, A.M., Larson, M.E., Golding, A.E., Pfeuti, C., Su, K.-C., Miller, A.L., Goryachev, A.B., and von Dassow, G. (2015). Activator–inhibitor coupling between Rho signalling and actin assembly makes the cell cortex an excitable medium. Nat. Cell Biol. 17, 1471–1483. 10.1038/ncb3251.

14. Aoki, K., Kondo, Y., Naoki, H., Hiratsuka, T., Itoh, R.E., and Matsuda, M. (2017). Propagating Wave of ERK Activation Orients Collective Cell Migration. Dev. Cell 43, 305–317.e5. 10.1016/j.devcel.2017.10.016.

15. Hino, N., Rossetti, L., Marín-Llauradó, A., Aoki, K., Trepat, X., Matsuda, M., and Hirashima, T. (2020). ERK-mediated mechanochemical waves direct collective cell polarization. Dev. Cell 53, 646–660.e8. 10.1016/j.devcel.2020.05.011.

16. De Simone, A., Evanitsky, M.N., Hayden, L., Cox, B.D., Wang, J., Tornini, V.A., Ou, J., Chao, A., Poss, K.D., and Di Talia, S. (2021). Control of osteoblast regeneration by a train of Erk activity waves. Nature 590, 129–133. 10.1038/s41586-020-03085-8.

17. Hubaud, A., Regev, I., Mahadevan, L., and Pourquié, O. (2017). Excitable Dynamics and Yap-Dependent Mechanical Cues Drive the Segmentation Clock. Cell 171, 668–682.e11. 10.1016/j.cell.2017.08.043.

18. Anand, G.M., Megale, H.C., Murphy, S.H., Weis, T., Lin, Z., He, Y., Wang, X., Liu, J., and Ramanathan, S. (2023). Controlling organoid symmetry breaking uncovers an excitable system underlying human axial elongation. Cell 186, 497–512.e23. 10.1016/j.cell.2022.12.043.

19. Leybaert, L., and Sanderson, M.J. (2012). Intercellular Ca2+ waves: mechanisms and function. Physiol. Rev. 92, 1359–1392. 10.1152/physrev.00029.2011.

20. Balaji, R., Bielmeier, C., Harz, H., Bates, J., Stadler, C., Hildebrand, A., and Classen, A.K. (2017). Calcium spikes, waves and oscillations in a large, patterned epithelial tissue. Sci. Rep. 7. 10.1038/srep42786.

21. Varadarajan, S., Chumki, S.A., Stephenson, R.E., Misterovich, E.R., Wu, J.L., Dudley, C.E., Erofeev, I.S., Goryachev, A.B., and Miller, A.L. (2022). Mechanosensitive calcium flashes promote sustained RhoA activation during tight junction remodeling. Journal of Cell Biology 221. 10.1083/jcb.202105107.

22. Bootman, M.D., and Bultynck, G. (2020). Fundamentals of cellular calcium signaling: A primer. Cold Spring Harb. Perspect. Biol. 12. 10.1101/cshperspect.a038802.

23. Webb, S.E., and Miller, A.L. (2003). Calcium signalling during embryonic development. Nat. Rev. Mol. Cell Biol. 4, 539–551. 10.1038/nrm1149.

24. Restrepo, S., and Basler, K. (2016). Drosophila wing imaginal discs respond to mechanical injury via slow InsP3R-mediated intercellular calcium waves. Nat. Commun. 7, 12450. 10.1038/ncomms12450.

25. Choi, B.J., Chen, Y.-C., and Desplan, C. (2025). Retinal calcium waves coordinate uniform tissue patterning of the Drosophila eye. Science 390, eady5541. 10.1126/science.ady5541.

26. Stower, M.J., Tyser, R.C.V., Thowfeequ, S., Zhou, F., Portela, M., Miti, K., Sugnaseelan, J., Lu, X., and Srinivas, S. (2025). Calcium signaling is required for anterior patterning in the mouse embryo. PLoS Biol. 23, e3003430. 10.1371/journal.pbio.3003430.

27. Takeuchi, Y., Narumi, R., Akiyama, R., Vitiello, E., Shirai, T., Tanimura, N., Kuromiya, K., Ishikawa, S., Kajita, M., Tada, M., et al. (2020). Calcium wave promotes cell extrusion. Curr. Biol. 30, 670–681.e6. 10.1016/j.cub.2019.11.089.

28. Antunes, M., Pereira, T., Cordeiro, J.V., Almeida, L., and Jacinto, A. (2013). Coordinated waves of actomyosin flow and apical cell constriction immediately after wounding. J. Cell Biol. 202, 365–379. 10.1083/jcb.201211039.

29. McDole, K., Guignard, L., Amat, F., Berger, A., Malandain, G., Royer, L.A., Turaga, S.C., Branson, K., and Keller, P.J. (2018). In Toto Imaging and Reconstruction of Post-Implantation Mouse Development at the Single-Cell Level. Cell 175, 859–876.e33. 10.1016/j.cell.2018.09.031.

30. Wang, J.X., Alvarez, Y.D., Tan, S.Z., Ranie, S.N., Stehbens, S.J., and White, M.D. (2026). Quantitative live imaging reveals PRICKLE1 controls junctional neural tube morphogenesis independent of Planar Cell Polarity. Nat. Commun. 17. 10.1038/s41467-026-71242-0.

31. Christodoulou, N., and Skourides, P.A. (2022). Distinct spatiotemporal contribution of morphogenetic events and mechanical tissue coupling during Xenopus neural tube closure. Development (Cambridge) 149. 10.1242/dev.200358.

32. Nikolopoulou, E., Galea, G.L., Rolo, A., Greene, N.D.E., and Copp, A.J. (2017). Neural tube closure: cellular, molecular and biomechanical mechanisms. Development 144, 552–566. 10.1242/dev.145904.

33. Moon, L.D., and Xiong, F. (2022). Mechanics of neural tube morphogenesis. Semin. Cell Dev. Biol. 130, 56–69. 10.1016/j.semcdb.2021.09.009.

34. Greene, N.D.E., and Copp, A.J. (2014). Neural tube defects. Annu. Rev. Neurosci. 37, 221–242. 10.1146/annurev-neuro-062012-170354.

35. Moran, D., and Rice, R.W. (1976). Action of papaverine and ionophore A23187 on neurulation. Nature 261, 497–499. 10.1038/261497a0.

36. Lee, H., and Nagele, R.G. (1979). Neural tube closure defects caused by papaverine in explanted early chick embryos. Teratology 20, 321–331. 10.1002/tera.1420200216.

37. Smedley, M.J., and Stanisstreet, M. (1986). Calcium and neurulation in mammalian embryos. Effects of cytoskeletal inhibitors and calcium antagonists on the neural folds of rat embryos. J. Embryol. Exp. Morphol. 93, 167–178. 10.1242/dev.93.1.167.

38. Ferreira, M.C., and Hilfer, S.R. (1993). Calcium regulation of neural fold formation: visualization of the actin cytoskeleton in living chick embryos. Dev. Biol. 159, 427–440.

39. Wallingford, J.B., Ewald, A.J., Harland, R.M., and Fraser, S.E. (2001). Calcium signaling during convergent extension in Xenopus. Current Biology 11, 652–661.

40. Belgacem, Y.H., and Borodinsky, L.N. (2011). Sonic hedgehog signaling is decoded by calcium spike activity in the developing spinal cord. PNAS 108. 10.1073/pnas.1018217108.

41. Abdul-Wajid, S., Morales-Diaz, H., Khairallah, S.M., and Smith, W.C. (2015). T-type Calcium Channel Regulation of Neural Tube Closure and EphrinA/EPHA Expression. Cell Rep. 13, 829–839. 10.1016/j.celrep.2015.09.035.

42. Sequerra, E.B., Goyal, R., Castro, P.A., Levin, J.B., and Borodinsky, L.N. (2018). NMDA receptor signaling is important for neural tube formation and for preventing antiepileptic drug-induced neural tube defects. Journal of Neuroscience 38, 4762–4773. 10.1523/JNEUROSCI.2634-17.2018.

43. Lee, H., and Nagele, R.G. (1986). Toxic and teratologic effects of verapamil on early chick embryos: Evidence for the involvement of calcium in neural tube closure. Teratology 33, 203–211. 10.1002/tera.1420330207.

44. Christodoulou, N., and Skourides, P.A.A. (2015). Cell-Autonomous Ca2+ Flashes Elicit Pulsed Contractions of an Apical Actin Network to Drive Apical Constriction during Neural Tube Closure. Cell Rep. 13, 2189–2202. 10.1016/j.celrep.2015.11.017.

45. Suzuki, M., Sato, M., Koyama, H., Hara, Y., Hayashi, K., Yasue, N., Imamura, H., Fujimori, T., Nagai, T., Campbell, R.E., et al. (2017). Distinct intracellular Ca2+ dynamics regulate apical constriction and differentially contribute to neural tube closure. Development (Cambridge) 144, 1307–1316. 10.1242/dev.141952.

46. Balashova, O.A., Panoutsopoulos, A.A., Visina, O., Selhub, J., Knoepfler, P.S., and Borodinsky, L.N. (2024). Noncanonical function of folate through folate receptor 1 during neural tube formation. Nat. Commun. 15. 10.1038/s41467-024-45775-1.

47. Brown, J.M., and García-García, M.J. (2018). Secretory pathway calcium atpase 1 (Spca1) controls mouse neural tube closure by regulating cytoskeletal dynamics. Development (Cambridge) 145. 10.1242/dev.170019.

48. Karzbrun, E., Khankhel, A.H., Megale, H.C., Glasauer, S.M.K., Wyle, Y., Britton, G., Warmflash, A., Kosik, K.S., Siggia, E.D., Shraiman, B.I., et al. (2021). Human neural tube morphogenesis in vitro by geometric constraints. Nature 599, 268–272. 10.1038/s41586-021-04026-9.

49. Gjorevski, N., Nikolaev, M., Brown, T.E., Mitrofanova, O., Brandenberg, N., DelRio, F.W., Yavitt, F.M., Liberali, P., Anseth, K.S., and Lutolf, M.P. (2022). Tissue geometry drives deterministic organoid patterning. Science 375. 10.1126/science.aaw9021.

50. Xue, X., Kim, Y.S., Ponce-Arias, A.I., O’Laughlin, R., Yan, R.Z., Kobayashi, N., Tshuva, R.Y., Tsai, Y.H., Sun, S., Zheng, Y., et al. (2024). A patterned human neural tube model using microfluidic gradients. Nature 628, 391–399. 10.1038/s41586-024-07204-7.

51. Haremaki, T., Metzger, J.J., Rito, T., Ozair, M.Z., Etoc, F., and Brivanlou, A.H. (2019). Self-organizing neuruloids model developmental aspects of Huntington’s disease in the ectodermal compartment. Nat. Biotechnol. 37, 1198–1208. 10.1038/s41587-019-0237-5.

52. Legnini, I., Emmenegger, L., Zappulo, A., Rybak-Wolf, A., Wurmus, R., Martinez, A.O., Jara, C.C., Boltengagen, A., Hessler, T., Mastrobuoni, G., et al. (2023). Spatiotemporal, optogenetic control of gene expression in organoids. Nat. Methods 20, 1544–1552. 10.1038/s41592-023-01986-w.

53. Yamanaka, Y., Hamidi, S., Yoshioka-Kobayashi, K., Munira, S., Sunadome, K., Zhang, Y., Kurokawa, Y., Ericsson, R., Mieda, A., Thompson, J.L., et al. (2023). Reconstituting human somitogenesis in vitro. Nature 614, 509–520. 10.1038/s41586-022-05649-2.

54. Zheng, Y., Xue, X., Resto-Irizarry, A.M., Li, Z., Shao, Y., Zhao, G., and Fu, J. (2019). Dorsal-ventral patterned neural cyst from human pluripotent stem cells in a neurogenic niche. Sci. Adv. 5, eaax5933. 10.1126/sciadv.aax5933.

55. Luo, T., Liu, C., Cheng, T., Zhao, G.Q., Huang, Y., Luan, J.Y., Guo, J., Liu, X., Wang, Y.F., Dong, Y., et al. (2025). Establishing dorsal-ventral patterning in human neural tube organoids with synthetic organizers. Cell Stem Cell 32, 1071–1086.e8. 10.1016/j.stem.2025.04.011.

56. Karzbrun, E., Kshirsagar, A., Cohen, S.R., Hanna, J.H., and Reiner, O. (2018). Human brain organoids on a chip reveal the physics of folding. Nat. Phys. 14, 515–522. 10.1038/s41567-018-0046-7.

57. Abdel Fattah, A.R., Daza, B., Rustandi, G., Berrocal-Rubio, M.Á., Gorissen, B., Poovathingal, S., Davie, K., Barrasa-Fano, J., Cóndor, M., Cao, X., et al. (2021). Actuation enhances patterning in human neural tube organoids. Nat. Commun. 12. 10.1038/s41467-021-22952-0.

58. Abdel Fattah, A.R., Kolaitis, N., Van Daele, K., Daza, B., Rustandi, A.G., and Ranga, A. (2023). Targeted mechanical stimulation via magnetic nanoparticles guides in vitro tissue development. Nat. Commun. 14. 10.1038/s41467-023-41037-8.

59. Gribaudo, S., Robert, R., van Sambeek, B., Mirdass, C., Lyubimova, A., Bouhali, K., Ferent, J., Morin, X., van Oudenaarden, A., and Nedelec, S. (2024). Self-organizing models of human trunk organogenesis recapitulate spinal cord and spine co-morphogenesis. Nat. Biotechnol. 42, 1243–1253. 10.1038/s41587-023-01956-9.

60. Jain, A., Gut, G., Sanchis-Calleja, F., Tschannen, R., He, Z., Luginbühl, N., Zenk, F., Chrisnandy, A., Streib, S., Harmel, C., et al. (2025). Morphodynamics of human early brain organoid development. Nature 644, 1010–1019. 10.1038/s41586-025-09151-3.

61. Xue, X., Sun, Y., Resto-Irizarry, A.M., Yuan, Y., Aw Yong, K.M., Zheng, Y., Weng, S., Shao, Y., Chai, Y., Studer, L., et al. (2018). Mechanics-guided embryonic patterning of neuroectoderm tissue from human pluripotent stem cells. Nat. Mater. 17, 633–641. 10.1038/s41563-018-0082-9.

62. Lancaster, M.A., Renner, M., Martin, C.A., Wenzel, D., Bicknell, L.S., Hurles, M.E., Homfray, T., Penninger, J.M., Jackson, A.P., and Knoblich, J.A. (2013). Cerebral organoids model human brain development and microcephaly. Nature 501, 373–379. 10.1038/nature12517.

63. Quadrato, G., Nguyen, T., Macosko, E.Z., Sherwood, J.L., Yang, S.M., Berger, D.R., Maria, N., Scholvin, J., Goldman, M., Kinney, J.P., et al. (2017). Cell diversity and network dynamics in photosensitive human brain organoids. Nature 545, 48–53. 10.1038/nature22047.

64. Velasco, S., Kedaigle, A.J., Simmons, S.K., Nash, A., Rocha, M., Quadrato, G., Paulsen, B., Nguyen, L., Adiconis, X., Regev, A., et al. (2019). Individual brain organoids reproducibly form cell diversity of the human cerebral cortex. Nature 570, 523–527. 10.1038/s41586-019-1289-x.

65. He, Z., Dony, L., Fleck, J.S., Szałata, A., Li, K.X., Slišković, I., Lin, H.C., Santel, M., Atamian, A., Quadrato, G., et al. (2024). An integrated transcriptomic cell atlas of human neural organoids. Nature 635, 690–698. 10.1038/s41586-024-08172-8.

66. Zeng, B., Liu, Z., Lu, Y., Zhong, S., Qin, S., Huang, L., Zeng, Y., Li, Z., Dong, H., Shi, Y., et al. (2023). The single-cell and spatial transcriptional landscape of human gastrulation and early brain development. Cell Stem Cell 30, 851–866.e7. 10.1016/j.stem.2023.04.016.

67. Hunter, G.L., Crawford, J.M., Genkins, J.Z., and Kiehart, D.P. (2014). Ion channels contribute to the regulation of cell sheet forces during Drosophila dorsal closure. Development (Cambridge) 141, 325–334. 10.1242/dev.097097.

68. Richa, P., Häring, M., Wang, Q., Roy Choudhury, A., Göpfert, M.C., Wolf, F., Großhans, J., and Kong, D. (2025). Synchronization in epithelial tissue morphogenesis. Curr. Biol. 35, 2495–2508.e4. 10.1016/j.cub.2025.03.066.

69. Hannezo, E., and Heisenberg, C.-P. (2019). Mechanochemical feedback loops in development and disease. Cell 178, 12–25. 10.1016/j.cell.2019.05.052.

70. Sahakyan, V., Duelen, R., Tam, W.L., Roberts, S.J., Grosemans, H., Berckmans, P., Ceccarelli, G., Pelizzo, G., Broccoli, V., Deprest, J., et al. (2018). Folic Acid Exposure Rescues Spina Bifida Aperta Phenotypes in Human Induced Pluripotent Stem Cell Model. Sci. Rep. 8. 10.1038/s41598-018-21103-8.

71. Juriloff, D.M., and Harris, M.J. (2012). A consideration of the evidence that genetic defects in planar cell polarity contribute to the etiology of human neural tube defects. Birth Defects Res. A Clin. Mol. Teratol. 94, 824–840. 10.1002/bdra.23079.

72. Wallingford, J.B., Niswander, L.A., Shaw, G.M., and Finnell, R.H. (2013). The Continuing Challenge of Understanding, Preventing, and Treating Neural Tube Defects. Science 339. 10.1126/science.1222002.

73. Tomson, T., Battino, D., Bonizzoni, E., Craig, J., Lindhout, D., Perucca, E., Sabers, A., Thomas, S.V., Vajda, F., and EURAP Study Group (2018). Comparative risk of major congenital malformations with eight different antiepileptic drugs: a prospective cohort study of the EURAP registry. Lancet Neurol. 17, 530–538. 10.1016/S1474-4422(18)30107-8.

74. Huebsch, N., Loskill, P., Mandegar, M.A., Marks, N.C., Sheehan, A.S., Ma, Z., Mathur, A., Nguyen, T.N., Yoo, J.C., Judge, L.M., et al. (2015). Automated video-based analysis of contractility and calcium flux in human-induced pluripotent stem cell-derived cardiomyocytes cultured over different spatial scales. Tissue Eng. Part C Methods 21, 467–479. 10.1089/ten.tec.2014.0283.

75. Jorge-Peñas, A., Izquierdo-Alvarez, A., Aguilar-Cuenca, R., Vicente-Manzanares, M., Garcia-Aznar, J.M., Van Oosterwyck, H., De-Juan-Pardo, E.M., Ortiz-De-Solorzano, C., and Muñoz-Barrutia, A. (2015). Free form deformation-based image registration improves accuracy of traction force microscopy. PLoS One 10. 10.1371/journal.pone.0144184.

76. Barrasa-Fano, J., Shapeti, A., Jorge-Peñas, Á., Barzegari, M., Sanz-Herrera, J.A., and Van Oosterwyck, H. (2021). TFMLAB: A MATLAB toolbox for 4D traction force microscopy. SoftwareX 15. 10.1016/j.softx.2021.100723.

77. Klein, S., Staring, M., Murphy, K., Viergever, M.A., and Pluim, J.P.W. (2010). Elastix: A toolbox for intensity-based medical image registration. IEEE Trans. Med. Imaging 29, 196–205. 10.1109/TMI.2009.2035616.

78. Shamonin, D.P., Bron, E.E., Lelieveldt, B.P.F., Smits, M., Klein, S., and Staring, M. (2014). Fast parallel image registration on CPU and GPU for diagnostic classification of Alzheimer’s disease. Front. Neuroinform. 7. 10.3389/fninf.2013.00050.

79. Poovathingal, S., Davie, K., Borm, L.E., Vandepoel, R., Poulvellarie, N., Verfaillie, A., Corthout, N., and Aerts, S. (2024). Nova-ST: Nano-patterned ultra-dense platform for spatial transcriptomics. Cell Reports Methods 4. 10.1016/j.crmeth.2024.100831.

80. Yao, Z., van Velthoven, C.T.J., Kunst, M., Zhang, M., McMillen, D., Lee, C., Jung, W., Goldy, J., Abdelhak, A., Aitken, M., et al. (2023). A high-resolution transcriptomic and spatial atlas of cell types in the whole mouse brain. Nature 624, 317–332. 10.1038/s41586-023-06812-z.

81. Chapman, S.C., Collignon, J., Schoenwolf, G.C., and Lumsden, A. (2001). Improved method for chick whole-embryo culture using a filter paper carrier. Developmental Dynamics 220, 284–289. 10.1002/1097-0177(20010301)220:3<284::AID-DVDY1102>3.0.CO;2-5.

